# A CSF myeloid population mirrors brain microglia-like cells and orchestrates neuroimmune dysregulation in treated HIV

**DOI:** 10.64898/2026.12.15.774078

**Authors:** Paraskevas Filippidis, Chang Lu, Alina P. S. Pang, Benjamin Orlinick, Leon Bichmann, Sameet Mehta, Bibhuprasad Das, Dagmar Zigackova, Niharika Singareddy, Francisco Machiavello Roman, Meg Palmatier, Xiaowen Xu, Josh Cyktor, Serena Spudich, Steven H. Kleinstein, Leah H. Rubin, Michael J. Corley, Shelli F. Farhadian

**Affiliations:** Department of Pathology, Yale School of Medicine, New Haven, CT, USA; Infectious Diseases Service, Department of Medicine, Lausanne University Hospital and University of Lausanne, Lausanne, Switzerland; Program in Computational Biology and Biomedical Informatics, Yale University, New Haven, CT, USA; Department of Medicine, Division of Geriatrics and Palliative Care, University of California San Diego, San Diego, CA, USA; Department of Internal Medicine, Section of Infectious Diseases, Yale School of Medicine, New Haven, CT, USA; Department of Immunobiology, Yale School of Medicine, New Haven, CT, USA; Center for Systems and Engineering Immunology, Yale School of Medicine, New Haven, CT, USA; Department of Genetics, Yale School of Medicine, New Haven, CT, USA; Keck Microarray Shared Resource, W.M. Keck Biotechnology Resource Laboratory, Yale School of Medicine, New Haven, CT, USA; Division of Infectious Diseases, Department of Medicine, University of Pittsburgh School of Medicine, Pittsburgh, PA, USA; Department of Neurology, Yale School of Medicine, New Haven, CT, USA; Departments of Neurology, Psychiatry and Behavioral Sciences, Molecular and Comparative Pathobiology, and Epidemiology, Johns Hopkins University, Baltimore, MD, USA; Department of Epidemiology of Microbial Diseases, Yale School of Public Health, New Haven, CT, USA

## Abstract

Central nervous system (CNS) myeloid cells, including microglia and border-associated macrophages, orchestrate infection responses and drive chronic inflammation underlying neuroinflammatory and neurodegenerative diseases, yet they cannot be sampled in living people. Cerebrospinal fluid (CSF) microglia-like cells (MGLs) offer a window into this compartment, but their ontogeny, infection status, and clinical relevance are unknown. Here, we analyzed CSF and post-mortem brain myeloid cells from people with HIV, a chronic viral infection associated with persistent CNS myeloid activation despite suppressive antiretroviral therapy (ART). We integrate single-cell multiomics with targeted HIV DNA quantification, CSF proteomics, and cognitive phenotyping. We show that CSF MGLs mirror a CD204^high^ monocyte-derived brain myeloid population rather than embryonic parenchymal microglia, with a chromatin landscape poised for barrier surveillance. CSF CD204^+^ MGLs lacked detectable HIV DNA under ART, yet displayed coordinated transcriptional and epigenetic upregulation of chemoattractant and inflammatory programs, including a *CCL2*^+^ CD204^+^ subset, and orchestrated CSF immune cross-talk and signaling rewiring. Higher *CCL4* expression in transitioning CSF *CCL2*^−^ MGLs correlates with better processing speed and executive function in people with HIV. These findings establish CSF MGLs as an accessible mechanistic window into CNS border immunity and a potential therapeutic target in HIV-related brain injury on suppressive ART.

## INTRODUCTION

Once considered immunologically privileged, the central nervous system (CNS) is now known to be under continuous immune surveillance, concentrated at its borders: the meninges, choroid plexus, and perivascular spaces, where resident macrophages sample the cerebrospinal fluid (CSF) and relay peripheral signals to the parenchyma (1). This surveillance is essential for viral control but can become maladaptive if CNS immune cells remain activated after the threat has passed. Neuroinvasive viruses, in particular, may leave neurological sequelae that persist long after viral clearance, driven in large part by sustained activation of CNS myeloid cells (2, 3). Yet, how these cells adapt to chronic viral infection in humans, and how those adaptations relate to cognitive outcomes, remains poorly understood.

HIV offers a paradigm to address these questions: despite effective viral control with antiretroviral therapy (ART), people with HIV (PWH) frequently experience persistent CNS immune activation and neurocognitive impairment (4–7). A central driver of this chronic neuroinflammation is the sustained activation of CNS tissue-resident myeloid cells, which comprise parenchymal microglia and border-associated macrophages (BAMs) at the meningeal, perivascular, and choroid plexus interfaces (8–10). In PWH on long-term suppressive ART, post-mortem brain studies and animal models have established that a minority of parenchymal microglia and perivascular macrophages harbor intact, replication-competent HIV proviral DNA and low-level viral transcripts, contributing to the durable CNS viral reservoir that fuels local immune activation (11–20). Yet infected cells are rare; the vast majority of microglia in PWH on ART are uninfected. These so-called bystander microglia nonetheless display signs of chronic activation (21, 22). Numerous and transcriptionally altered, bystander microglia are therefore postulated to be major contributors to persistent neuroinflammation and cognitive impairment in PWH (16, 17).

These insights, however, derive almost entirely from end-of-life brain tissue. Autopsy captures a single terminal snapshot, confounded by death-related events, variable post-mortem intervals, and high rates of pre-death ART interruption, and cannot be linked to contemporaneous viral or cognitive measures or repeated over time. Advancing beyond descriptive accounts of CNS myeloid activation therefore requires a tractable window onto these cells in living people. Single-cell profiling of CSF has emerged as a powerful approach to interrogate the human CNS immune landscape *in vivo*. Single-cell RNA-sequencing studies of human CSF have identified a distinct subset of myeloid cells, termed microglia-like cells (MGLs), that express canonical microglial and neurodegenerative disease-associated transcripts, including *TREM2*, *APOE*, *C1QA/B/C*, *AXL*, *CTSB*, and the scavenger receptor *MSR1* (CD204) (8, 23–25). However, the ontological and anatomical relationship between CSF MGLs and brain microglia remains unresolved.

CNS myeloid cells arise from two distinct origins that converge on similar activation phenotypes: yolk-sac-derived disease-associated microglia (DAMs) and bone-marrow monocyte-derived disease inflammatory macrophages (DIMs), which acquire microglial signature genes in response to local CNS cues yet retain a monocyte-derived regulatory imprint (9, 26). Yolk-sac-derived DAMs and monocyte-derived DIMs share overlapping phagolysosomal, lipid-metabolic, and pro-inflammatory signatures (27–29). Recent human chimerism and trajectory studies indicate that circulating monocytes continuously engraft at the choroid plexus and leptomeningeal borders and differentiate into CSF MGLs and BAMs (9, 30, 31). Direct genetic lineage tracing using naturally occurring somatic mutations and mitochondrial DNA variants has further revealed that bone-marrow-derived myeloid cells contribute substantially to the human brain microglial compartment during aging (32). Whether CSF MGLs specifically mirror monocyte-derived brain resident DIMs or interface-resident myeloid states remains unknown. Resolving the identity and regulation of CSF MGLs is particularly critical in the context of treated HIV, where the mechanisms driving CNS myeloid cell activation and its clinical consequences remain unclear.

Here, we integrated single-nucleus transcriptomic and chromatin accessibility profiling of CSF and post-mortem brain tissue with targeted HIV DNA quantification in sorted CSF CD204^+^ MGLs, CSF high-throughput proteomics, and cognitive phenotyping. We demonstrate that CSF MGLs mirror a CD204^high^ monocyte-derived brain resident microglia-like cell population rather than homeostatic yolk-sac-derived microglia, and are governed by a monocyte-derived chromatin landscape poised for barrier surveillance. Furthermore, we show that CSF CD204^high^ MGLs lack detectable HIV DNA during suppressive ART, establishing them as an uninfected bystander population that undergoes multi-omic chemoattractant amplification, loss of osteopontin (*SPP1*) signaling, and state-specific *CCL4* expression linked to processing speed and executive function in PWH. More broadly, these findings establish CSF MGLs as an accessible window into how CNS border myeloid cells adapt to persistent viral infection in living humans.

## RESULTS

### Single-cell multiomic sequencing of CSF and post-mortem brain tissue

A total of 44,697 CSF cells were isolated from thirteen participants (seven PWH and six PWoH). PWH were neurologically asymptomatic and had been on ART for a median duration of 16 years (IQR: 10.5-21), and had a median CD4 count of 470 cells/µL (IQR: 401.5–651.5). Detailed participant characteristics and cross-group comparisons are shown in **Table S1**. CSF was profiled using single-nucleus RNA-sequencing (snRNA-seq) and single-nucleus assay for transposase-accessible chromatin sequencing (snATAC-seq). Fresh-frozen choroid plexus and adjacent brain parenchyma tissue, collected through the National NeuroHIV Tissue Consortium (33), was profiled using snRNA-seq. These tissues were archived from eight deceased donors with HIV (five viremic and three recently virally suppressed at the time of death) and three donors without HIV who consented to autopsy-based research prior to death. Characteristics of brain tissue donors are shown in **Table S2**. A total of 115,725 brain cells were analyzed.

### Transcriptomic profiling of myeloid cells reveals a continuum of microglia cell states in the CSF

Consistent with prior studies (24, 25), CSF cells were exclusively immune cells, dominated by T cells (median 87.4%), followed by myeloid cells (median 9.5%), NK cells (median 1.3%) and B cells (median 0.5%) (**Figure S1**). CSF myeloid cells were further subclustered and annotated based on canonical marker genes into classical CD14^high^ monocytes, four dendritic cell subtypes (DC1, DC2, DC3/monocyte-derived, and asDC) (8, 34), BAMs, and MGLs (**Figure 1A-C**). MGLs and BAMs accounted for 1.8% of CSF cells (range 0.4-8.3%) and expressed previously described microglia-like features including *APOE, CTSB, TREM2, and C1QA/B/C* (24, 25). MGLs were further divided into two subsets based on the expression of the monocyte chemoattractant *CCL2* (MCP-1) and related genes (*CCL2* signature) and expressed high levels of the scavenger receptor *MSR1* (CD204). The *CCL2* signature included *CCL2*, *CCL3, CCL3L1, CCL4*, *CCL4L2, EGR2, EGR3, and FOSB* (**Figure 1A-C; Figure S2A-B**). Of note, while we differentiated BAMs from MGL in the CSF based on expression of *LYVE1*, *CD163*, *MRC1*, *MARCO*, and *F13A1* canonical macrophage genes, BAMs generally display a high feature overlap with MGLs (8, 35); therefore, we considered BAMs as part of the CSF MGL compartment and systematically included them in MGL-focused downstream transcriptomic analyses.

**Figure 1.**
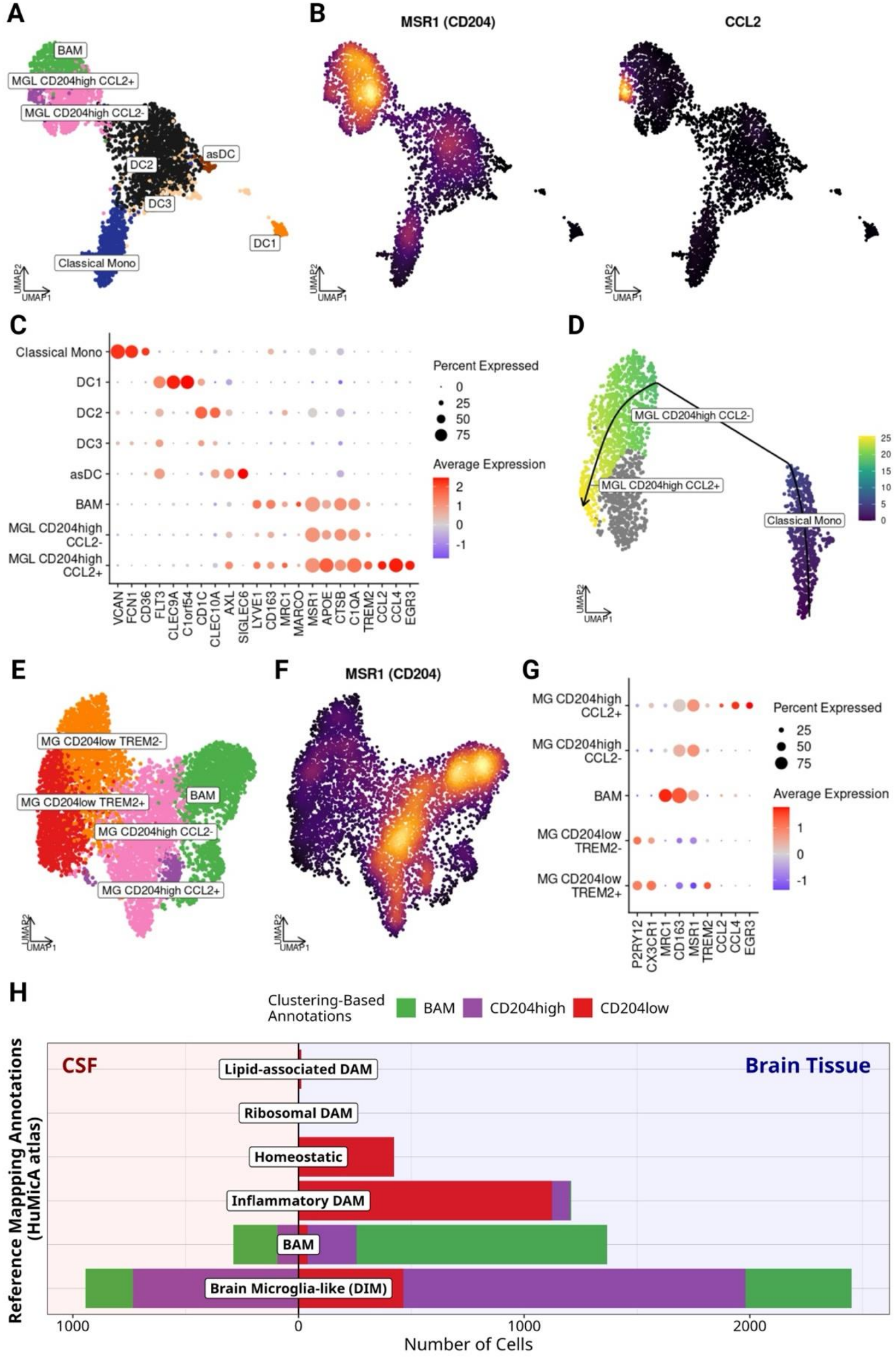
CSF microglia-like cells reflect CD204high monocyte-derived brain macrophages. **(A)** UMAP visualization of subclustered CSF myeloid cells showing major transcriptionally defined clusters, including classical monocytes, dendritic cell subsets (DC1–3, asDC), border-associated macrophages (BAM), and microglia-like (MGL) subpopulations distinguished by *CCL2* expression. **(B)** UMAP showing the density of *MSR1* (CD204) and *CCL2* expression across CSF myeloid subsets. BAM and MGL in the CSF display high expression of *MSR1* (CD204), and a subset of MGL displays high expression of *CCL2*. **(C)** Dot plot showing expression levels and percentages of cells expressing representative marker genes across myeloid clusters. **(D)** Pseudotime trajectory analysis of MGL suggesting a transition from classical monocytes toward CD204^high^ MGL, and from *CCL2*^−^ to *CCL2*^+^ states. Classical monocytes, MGLs and BAMs were included in this subclustering analysis. Color scale shows pseudotime, with increasing values representing more terminal states. Grey cells correspond to BAMs. **(E)** UMAP of brain myeloid cells subclustered into *CCL2*^−^/*CCL2*^+^ CD204^high^ microglia, CD204^low^ *TREM2*^−^/*TREM2*^+^ microglia, and BAM populations, based on canonical marker genes. **(F)** UMAP showing the density of *MSR1* (CD204) expression across brain myeloid subsets. Brain microglia can be divided into CD204^high^ and CD204^low^ subtypes. **(G)** Dot plot of representative marker genes distinguishing CD204^high^, CD204^low^, and BAM subsets in the brain. **(H)** Cross-tissue reference mapping to the human microglia atlas (HuMicA) comparing CSF and brain myeloid populations. CSF contained microglia-like and BAM populations, which reflected CD204^high^ microglia in the brain. Brain tissue was additionally enriched for CD204^low^ microglia, which were not detected in the CSF.

To ask whether *CCL2*^−^ and *CCL2*^+^ CD204^high^ MGL represent discrete populations or a continuum, we ordered cells along pseudotime, using CD14^high^ classical monocytes as the root, given the proposed monocyte origin of MGLs (29, 35). Cells transitioned from classical monocytes to *CCL2*^−^ CD204^high^ MGL and then to *CCL2*^+^ CD204^high^ MGL (**Figure 1D**), suggesting that *CCL2*^+^ MGL represent a terminally differentiated, activated CSF MGL state.

### CSF MGLs reflect a subset of CD204^high^ brain microglia

Whether CSF MGL have a direct counterpart in brain tissue is unknown. We therefore sought to compare CSF MGLs to brain microglia and microglia-like cells. Among brain cells isolated from choroid plexus, we focused on the myeloid compartment, which was exclusively composed of microglia and BAMs. Brain microglia separated into two major populations based on CD204 (*MSR1*) expression: a *P2RY12*^+^ *CX3CR1*^+^ CD204^low^ subset (comprising *TREM2*^−^ and *TREM2*^+^ states) and a CD204^high^ subset (comprising *CCL2*^−^ and *CCL2*^+^ states), as well as a population of CD204^high^ BAMs (**Figure 1E-G**).

Having identified CD204^high^ microglia in brain tissue, we asked whether these cells are the tissue counterpart of CSF MGL. Using transcriptome-based reference mapping (36), we independently projected CSF cells and brain nuclei transcriptomes onto the Human Microglia Atlas, which defines six broad microglial states (28). Brain microglia spanned all six states, with CD204^low^ microglia mapping to homeostatic and disease-associated states. In contrast, CSF MGL mapped only to the atlas BAM and disease-inflammatory macrophage (DIM or brain monocyte-derived, microglia-like cells) states, which were also the states occupied by CD204^high^ brain microglia and BAMs (**Figure 1H**). Thus, CSF MGLs are the transcriptional counterpart to a defined, monocyte-derived CD204^high^ brain myeloid population, and CD204 (*MSR1*) distinguishes this population both within and across compartments.

### CSF chromatin accessibility landscapes reveal monocyte-derived epigenetic priming

To define the gene regulatory patterns underlying CSF MGL identity, we analyzed chromatin accessibility in CSF immune cells. Following quality control, the CSF ATAC dataset comprised 38,500 nuclei from 13 participants, including seven PWH and six PWoH (**Figure S4**). Projecting transcription factor motif deviations onto the global Uniform Manifold Approximation and Projection (UMAP) embedding revealed that the CSF MGL cluster possesses a unique cis-regulatory landscape (**Figure 2A**). First, CSF MGLs are enriched for MAF family motifs (*MAF, MAFA, MAFG, MAFF, NRL*); these features were shared with CSF CD14^+^ classical monocytes. *MAFB* and *MAF* are master regulators of monocyte-to-macrophage differentiation; their co-enrichment in CSF MGL and CSF monocytes is consistent with trajectory analysis demonstrating a monocyte-derived ontogeny that has engaged a CNS-macrophage maturation program (37, 38). CSF MGLs were further enriched for AP-1 superfamily motifs (*FOS, FOSL2, JUN*).

**Figure 2.**
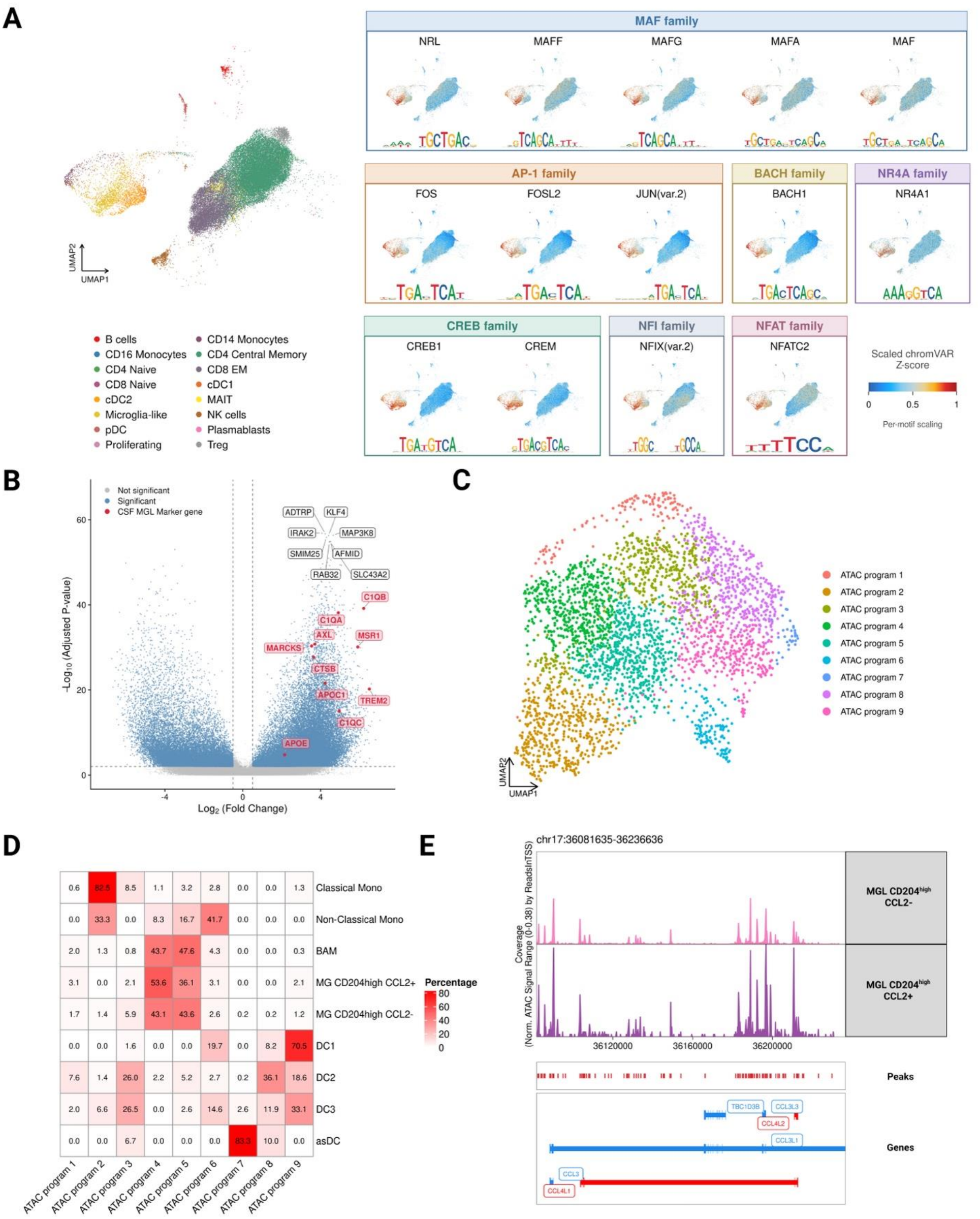
CSF microglia-like cells (MGL) exhibit tissue-adapted epigenetic priming for immune surveillance and inflammatory readiness. **(A)** Left: ATAC-seq-based UMAP projections of CSF cells combined from all donors. Right: chromVAR motif deviation scores for the top 14 transcription factor motifs enriched in CSF MGL compared to other CSF myeloid populations. **(B)** Volcano plot of differential chromatin accessibility peaks between microglia-like cells and all other CSF cell types, annotated by nearest gene. Each point represents a peak, with the x-axis showing log2 fold change and the y-axis showing -log10 adjusted p-value. Peaks meeting significance thresholds (FDR < 0.01, |log2FC| > 0.5) are shown in blue, with peaks near known CSF MGL marker genes (defined from RNA-based cell type annotation) highlighted in red; in addition to these, the top 8 most significant peaks with positive fold change are labeled by their nearest gene. **(C)** UMAP visualization of differential ATAC programs based on unsupervised clustering of chromatin accessibility of all CSF myeloid cells. **(D)** Heatmap displaying the percentage of nuclei of each program across annotated clusters. Programs 4 and 5 are exclusively utilized by microglia-like cells. **(E)** Chromatin accessibility at the *CCL3/CCL4* genomic loci (chr17) in MGLs (*CCL2*-signature defining genes). Aggregated signal is stratified by *CCL2* gene expression levels within the microglia-like cluster. The *CCL2*^+^ MGL subset displays distinct open chromatin peaks at the promoter and distal enhancer elements (boxes) compared to the *CCL2*^−^ subset, demonstrating concordance between epigenetic remodeling and *CCL2* gene expression.

In contrast to CD14^+^ monocytes, MGL were also strongly enriched for *NR4A1* (Nur77) and *CREB1* motifs (*CREB1, CREM)*. *NR4A1* is required for the development and survival of Ly6C^low^ patrolling monocytes (39). Within the brain, *NR4A1* is induced in resting microglia and acts as a negative feedback brake on NF-κB-driven inflammatory transcription (40–42). Combined accessibility of *NR4A1* and AP-1-related motifs suggests a dynamically poised, surveillance-like and stimulus-responsive activation state, distinct from the stable homeostatic program of parenchymal microglia driven by *SALL1*- or *P2RY12*-associated enhancers (39, 43–45).

Recent multiomic profiling of the aging human hippocampus resolved an age-associated monocyte-derived microglial population that dominates in the brains of older adults, and is distinguished by bZIP-dominated regulatory elements, with FOS showing the strongest age-correlated gain in chromatin accessibility (46). The AP-1 (FOS, FOSL2, JUN) and MAF-family landscape we identify in CSF MGLs corresponds to this monocyte-derived arm, whereas no CSF myeloid population reflected the transcription factor signature of embryonically derived microglia. CSF therefore appears to sample the monocyte-derived rather than the embryonically derived pole of the human brain myeloid compartment.

### CSF MGL chromatin is epigenetically primed for inflammatory readiness

To ask whether the CSF MGL transcriptional program reflects a stable, epigenetically encoded identity rather than a transient activation state, we profiled chromatin accessibility in CSF myeloid cells. By locating the nearest genes to those chromatin peaks that were significantly more accessible in CSF MGLs, we first confirmed the epigenetic priming of CSF MGL RNA markers including the complement genes *C1QA*, *C1QB* and *C1QC*, *AXL*, *CTSB*, *MARCKS*, *APOC1*, *TREM2* and *APOE*, and at *MSR1*, which encodes CD204 (24, 25) (**Figure 2B**). Among the most significant MGL-specific peaks were elements annotated to Krüppel-like factor 4 (*KLF4*), a master transcription factor that drives monocyte-to-macrophage differentiation (47). This *KLF4* epigenetic priming indicates that CSF MGLs rely on a monocyte-derived transcriptional network, distinguishing them from the classic yolk-sac-derived programs of resident parenchymal microglia (44, 48). Beyond identity genes, the accessible landscape points to cells held in a state poised for rapid pathogen sensing and high metabolic demand. Among the top peaks, we observed open loci for sustained innate immune signaling kinases (*IRAK2, MAP3K8*) (49, 50) and immunometabolic regulators (*SLC43A2*, *AFMID*) (51, 52). Increased accessibility at genes driving phagolysosomal trafficking (*RAB32*) (53) and lipid/membrane regulation (*ADTRP*, *SMIM25*) (54, 55) further highlights their specialized functional state. Together, this signature defines CSF MGLs not as quiescent resident cells, but as highly active, monocyte-derived sentinels epigenetically primed for barrier surveillance and clearance.

We next asked how epigenetic heterogeneity is organized across the CSF myeloid compartment. Clustering RNA-defined myeloid subtypes and states on their most variable accessible peaks (**Figure 2C-D)** segregated CSF myeloid cells into nine distinct epigenetically defined clusters, which we refer to as ATAC programs (**Figure 2C-D**). CSF MGLs were defined by unique programs (programs 4 and 5) that were absent in other monocyte-derived CSF myeloid populations. Both programs contained cells from all 13 participants (**Figure S5**). ATAC programs largely converged across BAMs and CCL2^−^ / CCL2^+^ MGLs, suggesting that epigenetic mechanisms drive cell state polarization within the CSF (**Figure 2D**). Because the *CCL2* signature defines MGL states transcriptomically, we examined chromatin accessibility at *CCL2*-related chemokine loci. Here, we found a clear concordance between gene expression and chromatin remodeling: MGLs expressing high levels of *CCL2*-signature genes had prominent peaks at the promoters and at candidate distal enhancer elements of *CCL3*, *CCL4* and their paralogs *CCL3L1*, *CCL3L3*, *CCL4L1* and *CCL4L2*, while the same elements were markedly less accessible in the CCL2^−^ subset, despite both subsets sharing MGL identity markers (**Figure 2E**). *CCL2*^+^ and *CCL2*^−^ states are thus distinguished not by stereotypical changes in chromatin organization but by targeted epigenetic remodeling at chemokine loci. Taken together, these epigenetic data support CSF MGLs as a distinct, CNS-adapted ontological population, rather than a transient activation state of infiltrating monocytes.

### Suppressed HIV drives coordinated multiomic upregulation of chemoattractant and inflammatory programs in CSF microglia-like cells

Chronic HIV infection is a persistent source of inflammatory cues in the CNS, even under suppressive ART; we therefore asked how the transcriptomic and epigenetic states of CSF MGLs are altered in PWH on ART. Comparing gene expression across CSF myeloid subsets (BAMs, classical monocytes, and CCL2^+/−^ MGLs) in virally suppressed PWH to PWoH, the most profound differences were observed in *CCL2*^+^ CD204^high^ MGLs, which in virally suppressed PWH displayed upregulated cytokine signaling (mainly IL-1 and Toll-like receptor cascades), type I and type II interferon responses, professional antigen processing and presentation (MHC class I/II presentation, cross-presentation, and TCR/PD-1 signaling), as well as viral infection and host-pathogen interaction pathways, relative to PWoH (**Figure 3A**). By contrast, these processes were broadly downregulated in CSF classical monocytes, indicating that the response is a property of the differentiated MGL compartment rather than of infiltrating monocytes.

**Figure 3.**
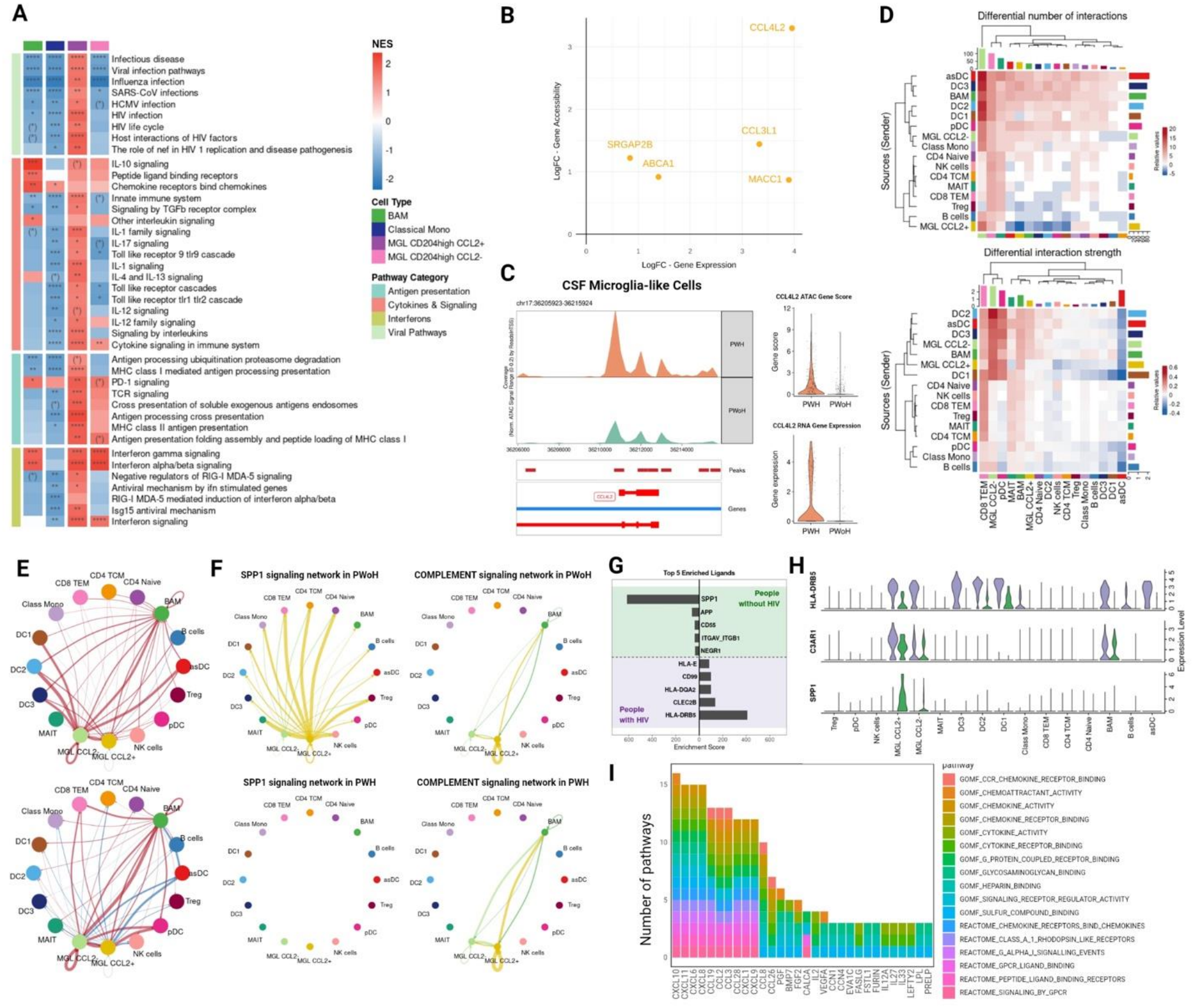
CSF microglia-like cells show HIV-associated transcriptomic, epigenetic, and intercellular signaling alterations despite viral suppression. **(A)** Heatmap of biological pathways enriched in CSF myeloid cell subsets of people with HIV compared to people without HIV based on Gene Set Enrichment Analysis using the Reactome database. Color scale and asterisks indicate normalized enrichment scores (NES) and adjusted significance levels, respectively (FDR q-value; *q<0.05, **q<0.01, ***q<0.001, ****q<0.0001, (*)0.05<q<0.1). Pathways are grouped into four major immune processes. **(B)** Scatter plot of genes exhibiting statistically significant changes in both RNA gene expression and ATAC gene activity score (FDR < 0.1, |log2FC| > 0.5 in both modalities) within microglia-like cells comparing PWH to PWoH. The x-axis and y-axis represent log2 fold changes in RNA expression and ATAC gene accessibility scores, respectively. All jointly significant genes show concordant upregulation in PWH. **(C)** Chromatin accessibility and gene expression at the *CCL4L2* locus (chr17:36,205,923-36,215,924) in microglia-like cells. Normalized ATAC coverage tracks are shown for PWoH and PWH (left), with called peaks and gene annotations displayed below. Violin plots (right) compare *CCL4L2* ATAC gene accessibility scores (top) and RNA expression levels (bottom) between PWoH and PWH, illustrating concordant epigenomic and transcriptomic upregulation of *CCL4L2* in PWH. **(D)** Heatmaps showing differential number (top) and strength (bottom) of inferred ligand–receptor interactions between CSF immune cell types in PWH versus PWoH. Warmer colors indicate increased connectivity or interaction strength in PWH. Senders and receivers are shown on the y-axis and x-axis, respectively. **(E)** Circle plots of signaling interaction strength for MGL as receivers (top) and as senders (bottom). Red and blue colors indicate increased and decreased interaction strength in PWH, respectively. Line width indicates the aggregated interaction strength for a given cell-cell communication. **(F)** Network visualization of *SPP1* (left) and complement (right) signaling pathways between CSF MGLs and other CSF immune cells in PWoH (top) and PWH (bottom). Line width indicates aggregated interaction strength. Line color indicates the myeloid subset of origin. **(G)** Top 5 ligands enriched across all cell types in PWoH and PWH, identified through cell-cell communication analysis. **(H)** Violin plots showing expression levels of *SPP1* (osteopontin), *C3AR1* (C3a receptor), and *HLA-DRB5* across CSF immune cell populations in PWoH (green) and PWH (purple). **(I)** Stacked bar plot of leading-edge proteins from Gene Set Enrichment Analysis (GSEA) of CSF supernatant proteomics comparing virally suppressed PWH (n = 28) to PWoH (n = 19). The x-axis displays leading-edge proteins ordered by the total number of significantly enriched Gene Ontology Molecular Function (GOMF) and Reactome pathways in which they participate (y-axis), color-coded by pathway identity.

We next assessed HIV-associated differences in chromatin accessibility within CSF MGLs. Differential accessibility analysis comparing PWH with PWoH identified nine differentially accessible peaks, of which eight were more accessible in PWH and one was more accessible in PWoH (FDR ≤ 0.05, |log2 fold change| ≥ 1; **Figure S6**). To identify coordinated locus-level changes, we integrated the two modalities and prioritized genes showing concordant differences in both RNA expression and chromatin accessibility. This identified a small set of genes concordantly upregulated at both the transcriptional and chromatin level in virally suppressed PWH, including the CC-chemokine paralogs *CCL3L1* and *CCL4L2* (**Figure 3B**). *CCL4L2*, a core component of the CCL2^+^ MGL activation signature, was the top concordantly upregulated locus across both modalities (log_2_ FC around 4.0 in RNA expression and >3.0 in ATAC gene activity). Accessibility at this locus was markedly heightened across the promoter and gene body in CSF MGLs from PWH relative to PWoH, tracking the increase in gene activity score and transcript levels (**Figure 3C**).

### CSF microglia-like cells orchestrate CSF immune cross-talk and undergo signaling rewiring in virally suppressed PWH

Given the pronounced upregulation of chemoattractant and antigen-presentation pathways in CSF MGLs, we next sought to define how these cells network with the broader CSF immune landscape and how chronic, ART-suppressed HIV alters these intercellular communications. Comparing the global CSF interactome between virally suppressed PWH and PWoH revealed widespread remodeling of both the total number and aggregated strength of ligand–receptor interactions across the CSF compartment (**Figure 3D**). Overall, differential interaction analysis demonstrated a broad increase in incoming signaling toward CD8^+^ effector memory T cells, *CCL2*^−^ CD204^high^ MGLs, plasmacytoid DCs, and BAMs in PWH, driven largely by myeloid senders (DC1, DC2, DC3, asDC, BAMs, and *CCL2*^−^/*CCL2*^+^ MGLs). Additionally, *CCL2*^+^ CD204^high^ MGLs exhibited a selective reduction in interaction strength with several CSF subsets in PWH (**Figure 3D**). Within the MGL compartment, incoming signaling to BAMs and *CCL2*^−^ MGLs was broadly heightened in PWH, originating mainly from DC subsets. Outgoing signaling from CSF MGLs to multiple lymphoid and dendritic cell targets was attenuated (blue lines) alongside targeted increases in paracrine cross-talk within the MGL/BAM axis (red lines) (**Figure 3E**).

The most striking change involved osteopontin (*SPP1*). In PWoH, *CCL2*^+^ CD204^high^ MGLs were the exclusive sender of *SPP1* signaling, with strong interactions to virtually all CSF T cell, NK cell, B cell, and myeloid subsets. This network was completely lost in virally suppressed PWH (**Figure 3F**). Complement signaling, by contrast, remained confined to paracrine and autocrine loops among BAMs, *CCL2*⁻ MGLs, and *CCL2*⁺ MGLs in both groups, but its strength within this triad was amplified in PWH (**Figure 3F**). Consistent with this, *SPP1* was the single most enriched ligand across the CSF interactome in PWoH, followed by *APP*, *CD55*, *ITGAV_ITGB1*, and *NEGR1*. In PWH, the top ligands were instead MHC class II (*HLA-DRB5*, *HLA-DQA2*) and non-classical MHC class I (*HLA-E*) molecules, together with *CLEC2B* and *CD99* (**Figure 3G**). These shifts were mirrored at the transcript level. *SPP1* was selectively expressed by *CCL2*^+^ CD204^high^ MGLs in PWoH and nearly absent in PWH. The complement receptor *C3AR1* (restricted to BAMs and *CCL2*⁻/*CCL2*⁺ MGLs) and *HLA-DRB5* (expressed across MGLs and dendritic cells) were upregulated in PWH (**Figure 3H**). Together, these findings indicate that viral suppression in PWH is accompanied by a functional shift in CSF MGL intercellular communication, characterized by a loss of *CCL2*^+^ MGL-mediated *SPP1* trophic/immunomodulatory signaling, coupled with heightened local complement cross-talk and MHC class II antigen-presentation networks.

### A chemokine-rich CSF milieu accompanies MGL activation in virally suppressed PWH

We next asked whether the chemoattractant program in CSF MGLs was reflected in the soluble CSF compartment. In protein-wise comparisons of the CSF proteome between virally suppressed PWH (n = 28) and PWoH (n = 19), no individual protein differed significantly after Benjamini–Hochberg correction. However, gene set enrichment analysis, which detects coordinated shifts across functionally related proteins, revealed enrichment for G-protein-coupled receptor (GPCR) signaling, glycosaminoglycan/heparin binding, and chemokine/chemoattractant activity pathways, with the leading-edge proteins dominated by interferon-inducible and myeloid-recruiting chemokines, including CCL2, CCL3, CXCL9, CXCL10, and CXCL11 (**Figure 3I**). The prominent enrichment of soluble CCL2 and CCL3 in the CSF supernatant directly mirrors the transcriptomic and epigenetic upregulation of the *CCL2* signature (and its *CCL3L1/CCL4L2* paralogs) identified in CSF MGLs. Together, these multiomic findings suggest that even under durable viral suppression, bystander CSF MGLs in PWH maintain an epigenetically reinforced pro-inflammatory and chemokine signaling state that shapes the soluble chemoattractant milieu of the CSF.

### CCL4 expression in transitioning *CCL2*⁻ microglia-like cells correlates with processing speed and executive function in PWH

Because the *CCL2*-driven chemoattractant program and its constituent CC-chemokine loci (*CCL4, CCL4L2, CCL3, CCL3L1*) emerged as a defining feature of HIV-associated MGL remodeling, we examined how it is distributed across CSF MGL states and whether it relates to cognitive performance. Across the CSF MGL compartment, the *CCL2* signature score was predominantly concentrated within activated *CCL2*^+^ CD204^high^ MGLs, with low expression observed in BAMs and *CCL2*^−^ CD204^high^ MGLs (**Figure 4A).** Comparing virally suppressed PWH to PWoH revealed a highly significant amplification of the composite *CCL2* signature score in *CCL2*^+^ CD204^high^ MGL (*P* < 0.001; **Figure 4B**). This elevation was driven by coordinated upregulation across nearly all signature-defining genes (7 out of 8), comprising the myeloid chemoattractants *CCL4*, *CCL3*, *CCL4L2*, *CCL3L1*, and *CCL2*, as well as the transcription factors *EGR3* and *FOSB* (**Figure 4B**).

**Figure 4.**
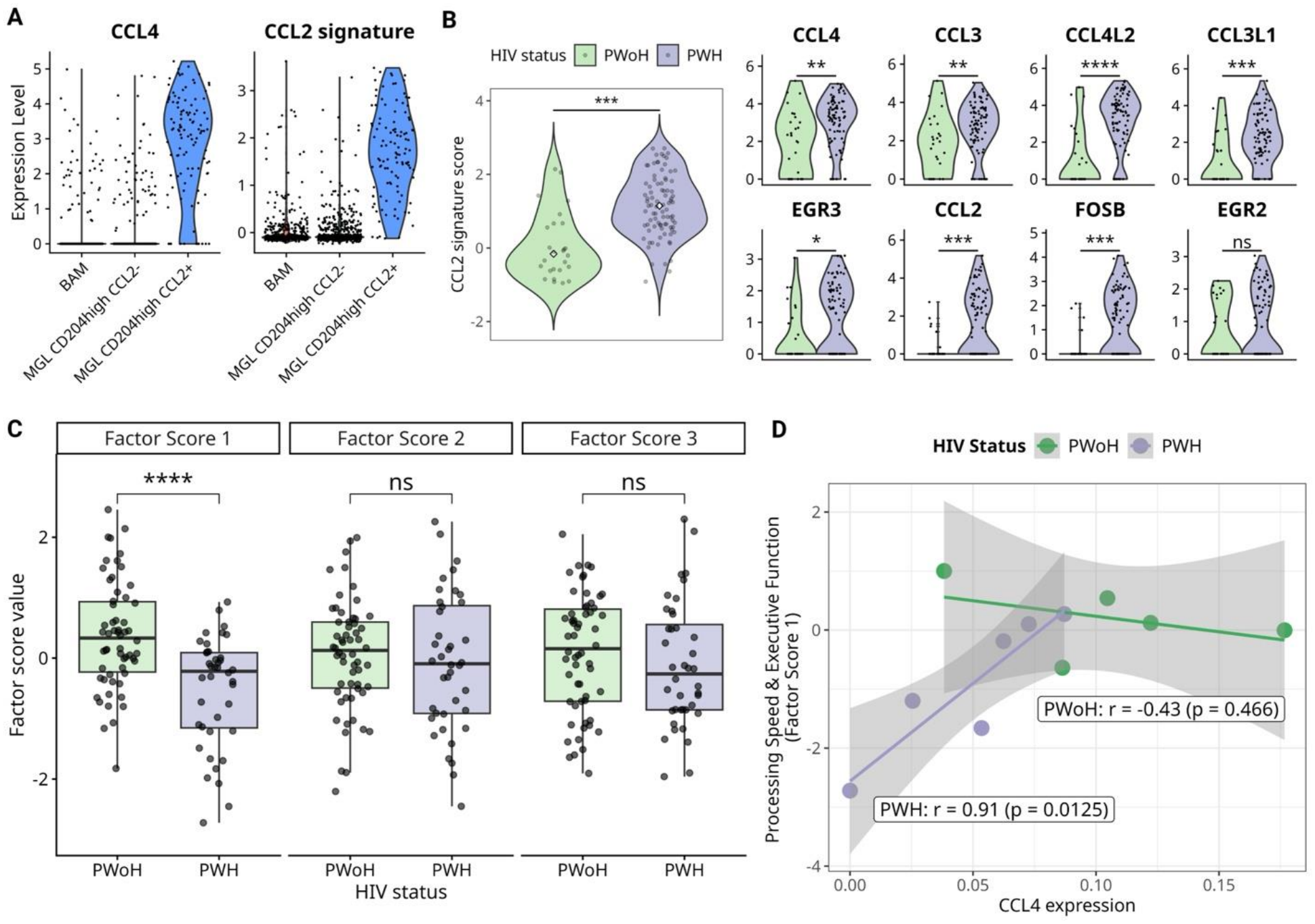
Amplification of the *CCL2* signature in CSF MGLs and association of *CCL4* expression with preserved executive function in people with HIV (PWH) **(A)** Violin plots illustrating the individual expression level of *CCL4* (left) and the aggregate *CCL2* signature score (right) across CSF macrophage subsets: border-associated macrophages (BAM), *CCL2*-negative microglia-like cells (MGL CD204^high^ *CCL2*^−^), and *CCL2*-positive microglia-like cells (MGL CD204^high^ *CCL2*^+^). The *CCL2* signature was defined by the genes that robustly classified the *CCL2*^+^ CD204^high^ MGL cluster compared to *CCL2*^−^ CD204^high^ MGL cluster and BAMs (average log_2_ fold-change >1; AUC>0.7; frequency of expressing cells within the *CCL2*^+^ CD204^high^ MGL cluster > 0.40; frequency of expressing cells in control clusters < 0.1); the signature included *CCL2*, *CCL3*, *CCL3L1*, *CCL4*, *CCL4L2*, *EGR2*, *EGR3*, and *FOSB*. **(B)** Violin plots comparing the overall *CCL2* signature score (left) and the expression levels of *CCL2*-signature-defining genes (right) between people without HIV (PWoH, green) and people with HIV (PWH, purple) in CD204^high^ *CCL2*^+^ MGLs. Asterisks denote statistical significance (****: P<0.0001, ***: P<0.001, **: P<0.01, *: P<0.05, ns: P>0.05). **(C)** Box plots comparing Factor Scores 1 (processing speed and executive function), 2 (motor function), and 3 (verbal episodic memory) between PWH and PWoH within the broader HARC cohort (n = 40 PWH, n = 58 PWoH). Box bounds represent the 25th and 75th percentiles (interquartile range, IQR), the center line indicates the median, whiskers extend to 1.5 × IQR, and dots represent individual participants. Statistical significance was assessed using a two-sided Wilcoxon rank-sum test (****: P<0.0001; ns: P>0.05). **(D)** Scatter plot showing the relationship (Pearson correlation, r) between *CCL4* expression in CD204^high^ *CCL2*^−^ MGLs and cognitive performance (Processing Speed & Executive Function, Factor Score 1; higher values indicate better cognitive performance), showing a significant association in PWH (r = 0.91, P = 0.0125; n = 6), not observed in PWoH (r = -0.43, P = 0.466; n = 5). The difference in slopes between PWH and PWoH (interaction between Factor Score 1 and HIV status) is statistically significant (P = 0.006).

Cognitive impairment persists in many PWH despite viral suppression, raising the question of whether this amplified CSF MGL chemokine program relates to neurocognitive performance. In the broader Yale HIV-Associated Reservoirs and Comorbidities (HARC) cohort (n = 40 PWH and 58 PWoH), processing speed and executive function (Factor Score 1, one of three orthogonal cognitive domain scores; Methods) was significantly impaired in PWH compared to PWoH (−0.219 versus 0.331, P < 0.001; **Figure 4C**) (56). Within the CSF MGL gene signature, we focused specifically on *CCL4*, a natural ligand for the HIV co-receptor CCR5 that has previously been linked to neuroprotective effects against HIV neurotoxicity *in vitro* and in animal models (57–59), in relation to the significantly altered cognitive factor score noted above. In a small subset of participants (n = 11) who had undergone both single-cell multiomic profiling as well as cognitive testing, stratifying by MGL activation state revealed a correlation between higher *CCL4* expression in *CCL2*^−^ MGLs with better processing speed and executive function (r = 0.91, P = 0.0125), an association that was absent in PWoH (r = -0.43, P = 0.466; difference by HIV status: P = 0.006) (**Figure 4D**). This relationship was specific to the transitioning *CCL2*^−^ MGL pool rather than *CCL2*^+^ MGLs, where *CCL4* expression was uniformly saturated (**Figure 4A**). Together, these findings indicate that the *CCL2*/*CCL4* transcriptional program is markedly amplified in CSF MGLs from PWH. They further show that, during suppressive ART, higher *CCL4* induction within the less-polarized *CCL2*⁻ MGL state is associated with better processing speed and executive function scores.

### CSF CD204^+^ MGLs are not a viral reservoir in PWH on suppressive ART

Brain myeloid cells are targets for HIV infection and are potential viral reservoirs. We therefore sought to determine whether CSF MGLs harbor HIV DNA *in vivo*. Leveraging our transcriptomic finding that CD204 specifically distinguishes CSF MGLs and BAMs from other CSF immune populations, we developed a fluorescence-activated cell sorting (FACS) strategy in an independent cohort of PWH (six virally suppressed on ART and one viremic off ART) to isolate live, lineage-negative (CD3^−^ CD20^−^) CD204^+^ MGLs alongside paired CSF and peripheral blood CD4^+^ T cells. Across six virally suppressed individuals on ART, and one viremic individual off ART (who had plasma and CSF clinical viral loads of 748 and 87 copies/mL, respectively), we sorted a median of 11,840 CSF CD4^+^ T cells (range: 5,562–22,000) and 79 CSF CD204^+^ MGLs (range: 15–513), with CD204^+^ cells accounting for a substantial fraction of the non-lymphoid CSF compartment (representative gating showing 35.1% of CD3^−^ CD20^−^ cells) (**Figure 5A**).

**Figure 5.**
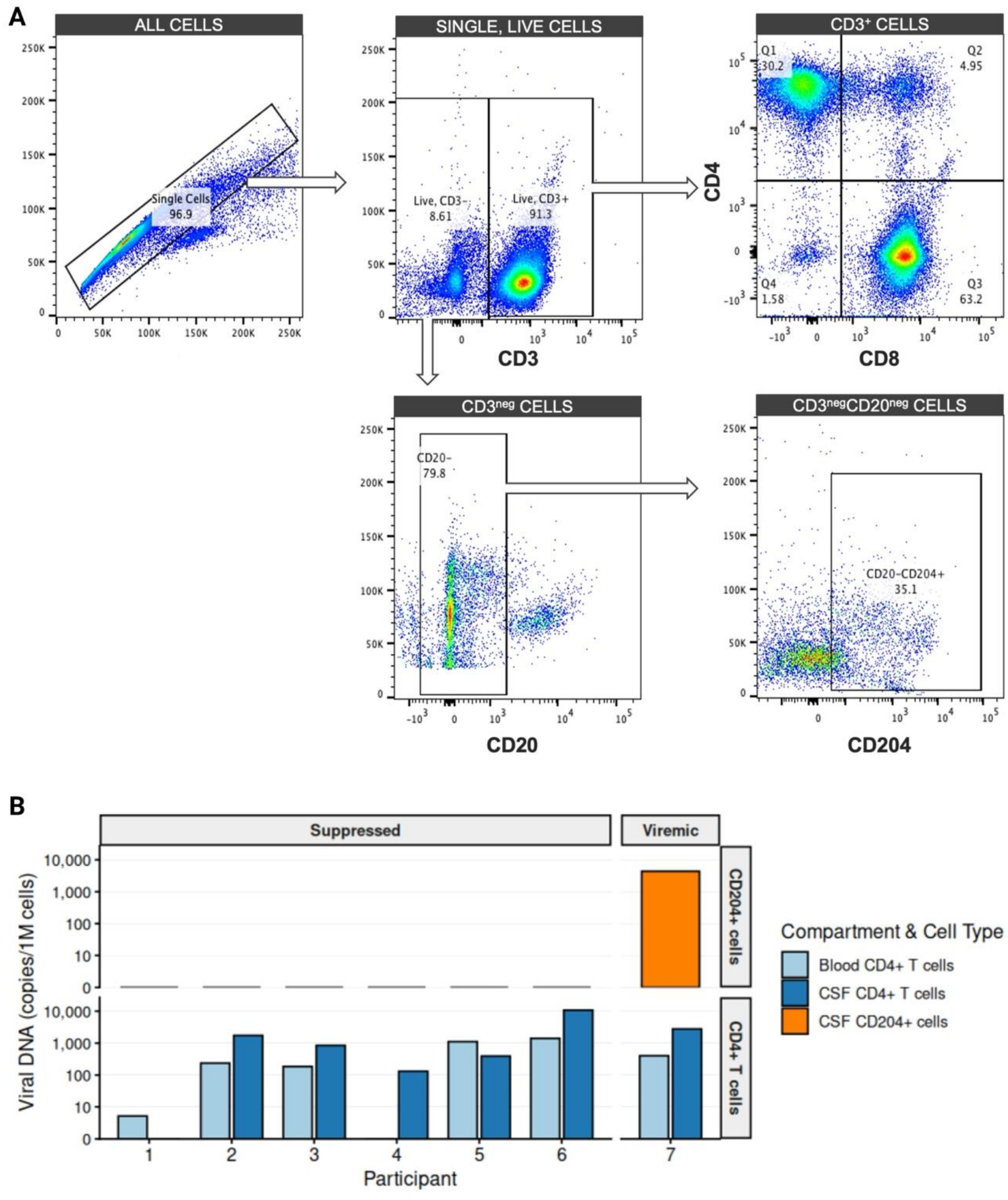
CSF CD204^+^ microglia-like cells harbor HIV DNA in a viremic individual with HIV but not in PWH with virological suppression. **(A**) Sequential gating strategy used for the isolation of CD204^+^ microglia-like cells from CSF. Arrows indicate the lineage-negative selection process. Values within rectangles represent the percentage of events within each gate. **(B)** Levels of total HIV DNA (copies per 1 million cells) measured by quantitative PCR across three separate cellular subsets: blood CD4^+^ T cells (light blue), CSF CD4^+^ T cells (dark blue), and CSF CD204^+^ cells (orange). Data are shown for seven individual participants, classified by their clinical status: “Suppressed” (plasma viral load <50 copies/mL on antiretroviral therapy) for participants 1-6, and “Viremic” (plasma viral load 748 copies/mL; off therapy) for participant 7. No viral DNA was detected in CSF CD204^+^ myeloid cells in virally suppressed PWH.

Using a highly sensitive quantitative PCR assay for total HIV DNA, we detected viral DNA in peripheral blood CD4^+^ T cells from 5 of 6 virally suppressed participants (median 236 copies/10^6^ cells, IQR 5-1112) and in CSF CD4^+^ T cells from 5 of 6 virally suppressed participants (median 847 copies/10^6^ cells, IQR 132-2769). In the single viremic individual, HIV DNA was detected in both blood and CSF CD4^+^ T cells (**Figure 5B**). Notably, in participants with HIV DNA detected in both blood and CSF CD4^+^ T cells, HIV DNA levels in CSF CD4^+^ T cells frequently exceeded those in matched peripheral blood CD4^+^ T cells. In contrast, HIV DNA was not detected in sorted CSF CD204^+^ MGLs across all six virally suppressed PWH. High levels of viral DNA (4,368 copies/10^6^ cells) were detected in the CSF CD204^+^ MGLs of the only viremic individual (**Figure 5B**). These results suggest that CSF CD204^+^ MGLs may be permissive to HIV infection during active viral replication, yet they do not harbor a stable proviral reservoir during long-term suppressive ART. Consequently, any alterations observed in the CSF MGL compartment of virally suppressed PWH likely reflect chronic bystander activation of uninfected MGLs rather than direct alterations in latently infected cells.

## DISCUSSION

Viral infections of the central nervous system frequently leave a lasting neuroimmune imprint that outlasts control of the virus itself. In mouse models of West Nile and Zika virus infection, complement-dependent synapse elimination by microglia and persistent interferon-γ signaling from CNS-resident T cells drive cognitive deficits long after viral clearance (3, 60). HIV is the most prevalent example of this phenomenon. Despite durable plasma viral suppression on ART, neurocognitive impairment remains common among people with HIV and is accompanied by persistent CNS myeloid cell activation. CSF microglia-like cells, first identified in people with HIV (25), offer a rare window into this compartment. Their ontogeny, relationship to brain microglia, infection status, and clinical relevance, however, are unknown.

Here we integrated single-nucleus transcriptomic and epigenetic profiling, targeted viral reservoir quantification, CSF proteomics, and neurocognitive assessment to address these questions. We find that CSF MGLs appear to mirror an interface-resident, CD204^high^ monocyte-derived brain myeloid population rather than homeostatic parenchymal microglia, and their chromatin landscape carries a monocyte-derived regulatory imprint consistent with barrier surveillance. Second, during suppressive ART these cells showed no detectable HIV DNA, yet show coordinated transcriptional and epigenetic remodeling toward chemokine signaling, with amplified complement and MHC class II crosstalk and loss of osteopontin (*SPP1*) signaling. Finally, the induction of the CCR5 ligand *CCL4* within transitioning *CCL2*^−^ MGLs was associated with preserved cognitive function, suggesting a state-specific balance between neuroprotective and pathogenic myeloid programs in the CNS during treated HIV.

CSF MGLs may not be a proxy for parenchymal microglia. Cross-compartment reference mapping to brain myeloid subsets and the Human Microglia Atlas (28) revealed that the CSF is devoid of *P2RY12*^+^ *CX3CR1*^+^ CD204^low^ cells, the canonical embryonic yolk-sac-derived microglia that populate the brain parenchyma in both homeostatic and classic neurodegenerative disease-associated states (27). Instead, CSF MGLs map exclusively to CD204^high^ brain MGLs (also termed disease inflammatory macrophages) and BAMs (28, 29, 61). Our snATAC-seq data provide, to our knowledge, the first epigenetic explanation for this compartmental identity: rather than exhibiting open chromatin at yolk-sac microglial master regulators such as *SALL1* (43, 44), CSF MGLs are epigenetically defined by high accessibility at *KLF4,* a lineage-determining transcription factor essential for monocyte-to-macrophage differentiation (47), alongside enrichment for *NR4A1* (Nur77), AP-1, and MAF family motifs. Together with pseudotime trajectories linking CSF classical monocytes to *CCL2*^−^ and *CCL2*^+^ CD204^high^ MGLs, these findings align with recent human chimerism and fate-mapping studies demonstrating that circulating monocytes continuously engraft at the choroid plexus and leptomeningeal interfaces, where local CNS cues imprint a convergent microglia-like transcriptional identity (*TREM2, APOE, C1QA/B/C*) onto a monocyte-derived epigenetic scaffold (8, 26, 35). They also converge with complementary epigenomic and genetic lineage-tracing studies in the aging human brain, identifying an age-expanded, monocyte-derived microglial population (46) and demonstrating substantial bone-marrow-derived hematopoietic contribution to human microglia via somatic mutation and mitochondrial DNA tracing (32), placing CSF MGLs directly within the peripheral-origin arm of human CNS myeloid biology.

Resolving this monocyte-derived, interface-resident identity provides critical context for interpreting our HIV reservoir findings in sorted CSF CD204^+^ MGLs. Brain parenchymal microglia and perivascular macrophages are well-established targets of HIV infection that harbor both defective and intact proviruses despite long-term ART, albeit within a small minority of the total microglial pool (11–15, 17). In our cohort, while high levels of HIV DNA were readily detected in CSF CD204^+^ MGLs during untreated viremia, demonstrating that these cells are permissive to direct viral infection or phagocytic uptake of infected T cells *in vivo*, proviral DNA was completely undetectable in CSF CD204^+^ MGLs across all virally suppressed PWH, even in individuals with high sorted myeloid cell yields and abundant HIV DNA in paired CSF CD4^+^ T cells. This stark difference between parenchymal microglia and CSF MGLs during suppressive ART likely reflects their distinct cellular ontogeny and turnover kinetics. While yolk-sac-derived parenchymal microglia self-renew over decades with minimal peripheral replacement, allowing pre-ART proviral integrations to persist indefinitely (62, 63), monocyte-derived CSF MGLs and BAMs undergo substantially faster replacement at the blood–CSF and meningeal barriers (10, 35). Because peripheral hematopoietic cells progressively populate the human microglial niche with age (32, 46), an important open question is whether chronic HIV infection and persistent CNS inflammation accelerate this age-associated replacement of embryonically derived microglia by monocyte-derived cells, and how such turnover shapes both the long-term stability of the parenchymal viral reservoir and neurocognitive aging in PWH. This finding suggests that the pronounced phenotypic abnormalities of CSF MGLs in virally suppressed PWH are unlikely to be driven by cell-autonomous proviral integration, but rather represent a chronic bystander response likely fueled by low-level viral RNA or toxic viral proteins (e.g., Tat, Nef, gp120) released from persistently infected CSF CD4^+^ T cells or deeper parenchymal reservoirs (5, 16, 17).

Despite the absence of direct viral infection, bystander *CCL2*^+^ CD204^high^ MGLs in the CSF of virally suppressed PWH exhibited profound multi-omic remodeling and a hyper-reactive, proinflammatory state. Most strikingly, the *CCL2*^+^ MGL-driven *SPP1* network we identified in PWoH was completely abolished in virally suppressed PWH. At first glance, this loss of *SPP1* appears counterintuitive, as osteopontin is frequently elevated in the CNS of individuals with neurodegenerative diseases and moderate to severe HIV-associated neurocognitive impairment (64, 65). More recently, single-cell profiling of post-mortem brain tissue from ART-suppressed PWH identified parenchymal *SPP1*^+^ microglia as an active, pathogenic viral reservoir associated with glutamatergic neuronal injury (66), consistent with humanized mouse studies showing that global osteopontin knockdown reverses HIV-induced cognitive deficits (67). The contrasting pattern observed in our cohort likely reflects both the uninfected, monocyte-derived ontogeny of CSF MGLs and the context-dependent pleiotropy of osteopontin. In bone-marrow-derived macrophages and at physiological CNS interfaces, endogenous osteopontin is essential for maintaining cellular proteostasis and an anti-inflammatory metabolic balance (68) and coordinates perivascular phagocytic clearance (69). Moreover, osteopontin has been shown to directly counter HIV-1 Env-induced cortical neurite retraction via a β1-integrin and mTOR signaling axis (70). Thus, under the chronic type I and II interferon pressure observed in virally suppressed PWH, uninfected *CCL2*^+^ MGLs may be skewed away from a homeostatic, proteostatic, and neurite-supportive *SPP1*^+^ program. The loss of *SPP1* signaling in PWH is accompanied by a shift toward a pro-inflammatory state dominated by MHC class II antigen presentation to CD4^+^ T cells and amplified autocrine/paracrine complement signaling (*C3–C3AR1*) across the BAM–CCL2^−^ MGL–CCL2^+^ MGL triad. Because aberrant *C3–C3AR1* activation on CNS myeloid cells is a well-established driver of pathological synaptic elimination and neurotoxicity in both viral and neurodegenerative disorders (3, 71, 72), the simultaneous loss of trophic *SPP1* signaling and amplification of local complement and MHC-II circuits highlights a profound remodeling of CSF border immunity in treated HIV.

Finally, we found that a CSF MGL state, even in the absence of overt infection, tracked with cognition. Although the composite *CCL2/CCL4* signature was globally elevated in *CCL2*^+^ MGLs from PWH, higher *CCL4* expression specifically within the less-polarized *CCL2*^−^ CD204^high^ MGL subset correlated with preserved processing speed and executive function. Mechanistically, this finding aligns with the established neuroprotective properties of β-chemokines in the CNS: as the most selective endogenous ligand for CCR5, CCL4 competes with neurotoxic viral proteins (such as gp120) and desensitizes neuronal and glial CCR5 signaling, a pathway whose inhibition has been shown to rescue cortical synaptic plasticity, CREB activation, and cognitive recovery in experimental models of HIV and brain injury (57–59, 73, 74). One explanation for the restriction to *CCL2*^−^ MGLs is dynamic range: *CCL4* is near-uniformly high in *CCL2*^+^ MGLs, which also carry the IL-1, TLR, IFN and C3AR1 programs and the loss of *SPP1* described above, whereas *CCL2*^−^ MGLs occupy an earlier transitional state in which *CCL4* varies between individuals. Testing whether *CCL4* induction in this state is protective will require functional and longitudinal work.

Several limitations qualify these findings. First, while we profiled nuclei from 11 post-mortem brain samples, these originated from different individuals than the CSF samples, and differences in tissue collection and experimental processing precluded their direct computational integration; we addressed this by using batch-resistant reference mapping across independent datasets, including an external human microglia atlas. Second, CSF myeloid cells are scarce: MGLs comprised under 2% of the CSF cells profiled, so the transcriptional, epigenetic and cell-cell communication findings draw on relatively few cells per participant, and peak-level differential accessibility in particular was limited in power. Third, we did not measure the origin of these cells directly. The monocyte-derived identity we describe is inferred from transcriptional and chromatin resemblance to monocyte-derived brain myeloid populations and from published human chimerism and lineage-tracing studies. Fourth, because CSF myeloid cells are scarce, sorted CD204^+^ MGL inputs for qPCR were smaller than CD4^+^ T cell inputs in several participants. While we cannot exclude the possibility of an ultra-rare proviral reservoir below the limit of detection of our cell inputs, the complete absence of HIV DNA in suppressed donors with over 450 sorted CD204^+^ MGLs, contrasted with robust detection in fewer cells from a viremic donor, suggests that CSF MGLs in treated HIV are largely uninfected. Finally, the study is cross-sectional and does not establish a causal role for MGLs in neuroimmune dysregulation, and the cognitive association we found rests on a small subgroup that will require replication in a larger cohort.

In conclusion, this multiomic investigation characterizes CSF CD204^+^ MGLs as an epigenetically distinct, monocyte-derived population of CNS border sentinels that mirror interface-resident CD204^high^ brain myeloid cells. Our findings suggest that during long-term suppressive ART, persistent myeloid activation in the CSF is sustained not by cell-autonomous proviral infection of CSF MGLs, but by chronic epigenetic and transcriptional remodeling of uninfected bystander cells. These findings establish CSF CD204^high^ MGLs as an accessible window into CNS border immunity in living people, and suggest that therapeutic strategies aimed at modulating bystander myeloid chromatin priming, restoring homeostatic *SPP1* signaling, or selectively targeting the *CCR5/CCL4* axis may help preserve neurocognitive health in PWH. More broadly, because CSF MGLs are continuously replenished from circulating monocytes and imprinted locally, they may provide accessible insights into CNS border immune activation in other infectious and post-infectious neurological syndromes.

## METHODS

### Sex as a biological variable

This study included both male and female human participants across the living CSF cohorts (9 of 28 [32.1%] female among PWH and 9 of 19 [47.4%] female among PWoH; **Table S1**), based on sex assigned at birth from physician-reported clinical records, and post-mortem brain tissue donors (**Table S2**; 2 of 8 [25.0%] female among donors with HIV and 0 of 3 female among donors without HIV). Sex was not considered as a biological variable in the primary single-cell multiomics, proteomics, sorting, or neurocognitive analyses, and the study was not powered to detect sex-specific effects; therefore, findings are reported in aggregate across sexes. Because HIV-associated neuroimmune dysregulation and myeloid remodeling occur in both sexes, the findings are expected to be broadly relevant across sexes, though dedicated sex-stratified studies will be required to determine whether sex modifies these pathways.

### Study participants and samples

#### Living CSF donors

All living participants were volunteers in the Yale HARC biorepository study. At a single research visit, participants donated blood and CSF, completed surveys on demographics and medical and social history, and underwent a cognitive test battery. PWH were on long-term antiretroviral therapy (ART), had no neurological symptoms, and had plasma and CSF HIV-1 RNA below 50 copies/mL when sampled with the exception of one participant in the cell sorting and HIV DNA group, who was off ART and viremic at the time of study visit. PWoH were healthy volunteers from the surrounding community, matched to PWH on age and sex assigned at birth. Their HIV-negative status was confirmed by plasma enzyme immunoassay. People were not enrolled if they were known to be pregnant, had a major neurological disease (for example multiple sclerosis or a seizure disorder), or had a known or suspected intracerebral mass lesion. Sex assigned at birth was taken from physician-reported clinical records; the study was not powered to test for sex-specific effects. Participant characteristics are summarized in **Table S1**.

### The participants were drawn into four overlapping analysis groups

#### Single-nucleus multiome group

CSF from 13 participants (7 PWH, 6 PWoH) was profiled by single-nucleus multiome sequencing. These are the participants described as CSF group 2 in Filippidis et al. (2026) (56); here their data were reanalyzed with a focus on myeloid cells. Matched peripheral blood mononuclear cells (PBMCs) were available and profiled at the same time for 11 of the 13 (6 PWH, 5 PWoH); one PWH and one PWoH had no PBMC sample. These were used only to improve clustering and myeloid annotation (see Method details). *CSF proteomics group.* CSF supernatant from 28 virally suppressed PWH and 19 PWoH, including the 13 participants from the single-nucleus multiome group. *Cell sorting and HIV DNA group.* A separate group of 7 PWH, 6 on suppressive ART (plasma HIV-1 RNA < 50 copies/mL) and 1 viremic and off ART (plasma HIV RNA 748 copies/mL; CSF HIV RNA 87 copies/mL). These were different from the participants in the two previous groups. Parent HARC *cognitive cohort.* The wider HARC cohort with complete neuropsychological testing (n = 98; 40 PWH, 58 PWoH), from which the single-nucleus multiome and CSF proteomics participants were drawn. Participants in this cohort who are not included in any of the assay groups above contributed cognitive testing data only, without accompanying CSF cell or supernatant profiling in the present study.

#### Post-mortem brain tissue donors

Fresh-frozen choroid plexus and adjacent brain parenchyma came from 11 deceased donors through the National NeuroHIV Tissue Consortium (NNTC): five viremic PWH, three PWH virally suppressed at death, and three PWoH. All donors had consented to autopsy-based research before death. The suppressed PWH had long-term ART and a last recorded plasma viral load below 200 copies/mL, measured 1–4 months before death. Donor characteristics are listed in **Table S2**.

### Study approval

Each living participant gave written informed consent. Protocols for lumbar puncture, blood sampling, questionnaires and neuropsychological testing were approved by the Yale University Institutional Review Board (HIC protocol no. 1502015318).

### Neurocognitive assessment

Cognition was measured with a combination of conventional neuropsychological tests and tablet-based tasks. The conventional tests came from the Global Neuropsychological Assessment: story learning and recall, perceptual comparison, and animal fluency (75). The digital tasks were given on the BrainBaseline Assessment of Cognition and Everyday Functioning platform (Clinical Ink): Stroop color naming and interference, symbol substitution, Trail Making Parts 1 and 2, n-back, spatial working memory, and finger tapping (76, 77). The 16 resulting test scores were reduced to a few domains by principal component analysis (PCA) with varimax rotation. The PCA was run on the whole HARC cohort with cognitive data (n = 98; 40 PWH, 58 PWoH), yielding three orthogonal factor scores: Factor Score 1 (FS1), processing speed and executive function; Factor Score 2 (FS2), motor function; Factor Score 3 (FS3), verbal episodic memory. Higher scores mean better performance. The factor loadings for this cohort are reported in Filippidis et al. (2026) (56). PHQ-9 and GAD-7 questionnaires were used to record depressive and anxiety symptoms.

### CSF and blood collection

At one visit, each participant gave up to 30 mL of CSF by lumbar puncture and up to 100 mL of venous blood. Processing started within 1 hour of sample collection. CSF cells were pelleted by two consecutive spins at 300 g for 10 min at room temperature. The cell-free supernatant was aspirated until ∼40 μL remained, then aliquoted and stored at −80 °C for proteomics. PBMCs were isolated from fresh whole blood by Ficoll density-gradient centrifugation in SepMate tubes.

### Nuclei isolation and single-nucleus multiome sequencing

Fresh CSF cells and PBMCs from the same participant went through nuclei isolation in parallel, and nuclei were used immediately. For CSF, the whole cell pellet was used. Nuclei were isolated with an optimized version of the 10x Genomics low-input nuclei isolation protocol (CG000365). The CSF nuclei were suspended in nuclei buffer following cell lysis, spun at 500 g for 5 min at 4 °C, and the supernatant was removed down to about 5 µL. PBMC nuclei were isolated with an adapted version of the standard-input 10x nuclei isolation protocol. Nuclei were counted using an automated cell counter (LUNA, Logos Biosystems). 15,000 nuclei in PBS with 0.04% BSA were centrifuged and resuspended in 5 µL nuclei buffer as described in CG000365. All nuclei were transposed and partitioned for snRNA-seq analysis. Gene expression and ATAC libraries were constructed with the Chromium Next GEM Single-Cell Multiome ATAC + Gene Expression kit following the manufacturer’s protocol (CG000338). Libraries were sequenced on an Illumina NovaSeq X. The target depth was 30,000 reads per nucleus for PBMC and 30,000-50,000 reads per nucleus for CSF.

### Nuclei isolation and sequencing of post-mortem brain tissue

Nuclei were purified from fresh-frozen tissue on an iodixanol density gradient, following a modified version of the Corces et al. protocol for post-mortem tissue (78). About 10 mg of tissue was homogenized in 1.5 mL of pre-chilled lysis buffer with a Dounce homogenizer, using 10 strokes with pestle A followed by 10 with pestle B. The homogenate was passed through a 70-µm filter to remove fibrous material, then spun at 500 g for 5 min at 4 °C. The pellet was resuspended in 600 µL of homogenization buffer and mixed with an equal volume of 50% iodixanol (OptiPrep), giving 25% iodixanol. This mixture was layered on top of 600 µL of 30% iodixanol over 600 µL of 40% iodixanol. The gradient was spun at 4,000 g for 30 min at 4 °C in a swinging-bucket rotor with the brake off. The myelin and debris layer at the top was discarded. About 300 µL of nuclei were isolated at the 30%/40% interface and diluted in 3 mL of wash buffer. Nuclei were pelleted (500 g, 5 min, 4 °C), resuspended in 50-100 µL of nuclei resuspension buffer, and counted after DAPI staining. Libraries were prepared with the Chromium Next GEM Single-Cell Multiome ATAC + Gene Expression kit and sequenced on an Illumina NovaSeq X Plus. Only the gene expression data from brain tissue were analyzed in this study.

### Sorting of CSF CD204⁺ cells

FACS processing was performed on all blood and CSF specimens, following our previously published protocol (24). For CSF, the entire CSF pellet was used. For blood samples, roughly 1 × 10^6^ PBMCs per experiment were resuspended in Brilliant Stain Buffer (BD, cat. 563794). To minimize nonspecific binding, cell suspensions were incubated at room temperature for 15 minutes with Human Fc Block (BD, cat. 564220). The staining cocktail was then added directly to the blocked suspensions for a 20-minute incubation at room temperature. The panel comprised the following fluorophore-conjugated reagents: anti-CD4 BV605 (clone OKT4; BioLegend, cat. 317437), anti-CD8 FITC (clone RPA-T8; Thermo Fisher Scientific, cat. BDB564526), anti-CD204 PE (clone 7c9c20; BioLegend, cat. 371903), anti-CD20 PE-Cy7 (clone 2H7; BioLegend, cat. 302311), anti-CD3 APC-eFluor780 (clone UCHT1; Invitrogen, cat. 47-0038-41), and eFluor506 Live/Dead (AmCyan; eBioscience, cat. 65-0866-14). After staining, cells were washed and brought up in 1× PBS supplemented with 0.5% FBS before acquisition. At the start of each sorting session, compensation was established using single-stain controls prepared for every fluorophore with either cells or UltraComp eBeads. Sorting was carried out on a BD FACSAria II instrument, and downstream gating was performed in FlowJo (v10.7.2) following the strategy depicted in **Figure 5A**, with cell counts recorded for each gated population.

### Quantification of total HIV DNA

Total HIV DNA was measured as previously described for samples with low cell numbers (79, 80). Briefly, cells were lysed in guanidinium hydrochloride containing proteinase K, followed by the addition of guanidinium thiocyanate and glycogen. Total nucleic acids were precipitated with isopropanol, washed with 70% ethanol, and resuspended for qPCR. HIV DNA was quantified using primers and probes targeting a conserved region of HIV-1 integrase. Cell equivalents were determined by parallel qPCR amplification of the host CCR5 gene, and HIV DNA levels were expressed as copies per million cell equivalents.

### snRNA-seq preprocessing and quality control

Gene expression reads were mapped to the GRCh38-2020-A human reference and counted with Cell Ranger v7.0.0 (cellranger count), with intronic reads included (81). Filtered feature-barcode matrices were loaded into Seurat v5.1.0 in R, one object per sample. Each barcode was prefixed with its sample name so that barcodes stayed unique after merging. Nuclei with 200 or fewer detected genes or with 20% or more mitochondrial reads were removed. After normalization and PCA on the unintegrated data, doublets were scored with scDblFinder with default parameters, run separately for each sample (82). Observed doublet rates were checked against those expected from loading density (about 0.8% per 1,000 nuclei recovered). Predicted doublets were removed after integration and clustering.

### snRNA-seq integration and clustering

Data were log-normalized (Seurat LogNormalize, scale factor 10,000) and the 2,000 most variable genes were selected with the variance-stabilizing transformation (vst) method. Immunoglobulin and T cell receptor genes, retrieved from Ensembl release 112 with biomaRt, were removed from the variable genes so that clonotype genes would not drive clustering. Data were scaled and reduced to 70 principal components. Participant-level batch effects were corrected with Harmony (83) through Seurat’s IntegrateLayers. A shared nearest-neighbor graph and UMAP embedding were built from the first 50 Harmony dimensions. Clusters were then identified with the Louvain algorithm at resolutions from 0.1 to 1.6. Cluster stability across resolutions was inspected with clustree (84); resolutions 0.8, 0.5 and 0.3 were used for CSF total immune cells (first clustering), myeloid cells (subclustering) and brain tissue annotation, respectively.

### Cell type annotation

Clusters were annotated by expression of canonical lineage markers and by cluster-specific genes from FindAllMarkers (Wilcoxon rank-sum test, positive markers only). Annotations were checked against level-2 labels predicted by Azimuth v0.4.6 with the human PBMC reference. Low-quality clusters, including marker-based suspected multiplets, low gene counts, and ambient RNA contamination were removed. UMAP was then recomputed on the remaining nuclei. A total of 44,697 CSF nuclei in 16 cell types and 115,725 brain tissue nuclei in 10 cell types were kept for downstream analysis (**Figures S1 and S3**). Since CSF holds few myeloid cells, available PBMC nuclei from 11 of the multiome participants (6 PWH, 5 PWoH) were included in the clustering step to increase the number of clustered cells, thereby defining myeloid subsets more reliably. PBMC data were used only for clustering and annotation; all other downstream analyses were limited to CSF nuclei. Nuclei annotated as classical monocytes, non-classical monocytes, DC1, DC2 or microglia-like cells in either compartment were taken out and reprocessed using the aforementioned steps. Louvain clustering was run at resolutions from 0.1 to 1.6 and reviewed with clustree, and resolution 0.5 was chosen. Clusters were manually annotated with a curated panel of myeloid marker genes (**Figure S2B**).

Genes distinguishing BAM, *CCL2*^−^ MGL and *CCL2*⁺ MGL in CSF were found with FindAllMarkers (Wilcoxon rank-sum test; average log2 fold change > 1, adjusted P < 0.05; **Figure S2A**). To define a *CCL2* gene signature, we ran FindAllMarkers with the ROC test across the same three CSF subsets. Genes were kept for *CCL2*⁺ MGL if they met all of the following: area under the ROC curve > 0.7; average log2 fold change > 1; detected in more than 40% of CCL2⁺ MGL; and detected in fewer than 10% of the comparison cells. Eight signature-defining genes were identified: *CCL2*, *CCL3*, *CCL3L1*, *CCL4*, *CCL4L2*, *EGR2*, *EGR3* and *FOSB*. For each cell, a signature score was computed with Seurat’s AddModuleScore. Density plots of individual genes on the UMAP were drawn with the R package Nebulosa (85).

### Trajectory inference

CSF classical monocytes, BAMs, *CCL2*^−^ MGLs and *CCL2*⁺ MGLs were included for trajectory analysis. Lineages were inferred with Slingshot on this UMAP, using the cluster labels and setting classical monocytes as the starting cluster, since MGL are thought to derive from monocytes. Slingshot pseudotime values were added to each cell for each lineage.

### Reference mapping

CSF MGLs and brain myeloid cells were each projected onto the Human Microglia Atlas (28). The atlas Seurat object was log-normalized, 2,000 variable genes were selected (vst), and the data were scaled and reduced by PCA (50 components). Transfer anchors were found with FindTransferAnchors, and MapQuery transferred atlas labels. Cells with a prediction score below 0.5 were excluded. For display, related atlas states were combined into homeostatic (Homeos1, Homeos2, Homeos3), inflammatory DAM (Inflam.DAM), ribosomal DAM (Ribo.DAM1, Ribo.DAM2), lipid-associated DAM (Lipo.DAM), brain microglia-like (DIMs), and BAM (MAC). Counts of mapped cells were then cross-tabulated with the clustering-based labels in each tissue.

### Differential gene expression

For each cell type, raw counts were summed across all cells from the same participant (pseudobulk approach). Participants with fewer than 3 cells of a type were dropped from that type’s analysis. A cell type was analyzed only if at least 3 participants per group remained. Genes with no counts in any pseudobulk sample were removed. Models were fitted in DESeq2 v1.48.1 (86) with HIV status as the only term for comparison (PWoH as reference). Independent filtering was used, and P values were adjusted by Benjamini–Hochberg. Genes with average log-fold changes of >0 were considered up-regulated, and <0 down-regulated. Gene set enrichment analysis (GSEA) was run with clusterProfiler using the fgsea algorithm on genes preranked by their DESeq2 Wald statistic. Ranked lists were tested against Reactome gene sets from MSigDB (v2024.1, human) (87). Normalized enrichment scores (NES) and q-values were collected for every cell type, with FDR q-values < 0.05 considered statistically significant.

### Cell-cell communication analysis

Ligand-receptor communication among CSF cells was inferred with CellChat v2.1.0 (88), separately for PWH and PWoH. Final, subclustering-derived myeloid labels were combined with the labels of all other CSF cells using unique cell barcodes. Cell types with fewer than 100 CSF nuclei in total were excluded. Normalized expression was limited to ligand and receptor genes in CellChatDB (human). All database categories were used except for non-protein signaling. For each group, over-expressed genes and interactions were identified with default settings. Communication probabilities were computed with the truncated-mean (“triMean”) method. Interactions were kept only if at least 10 cells of each partner type were present. Communication was then summarized by signaling pathway and aggregated into networks, and network centrality was computed. The two group objects were merged with PWoH as reference. PWH and PWoH were compared by total number and strength of interactions, by differential interaction heatmaps and circle plots, and by networks for selected pathways. To find ligand-receptor pairs whose genes changed with HIV status, differential expression between groups was tested within each cell type using CellChat’s Wilcoxon implementation. Results were mapped onto the inferred interactions. Pairs were called up in PWH if the ligand was higher in PWH (log fold change > 0.05), and called down in PWH if the ligand was higher in PWoH (log fold change < −0.05). Ligands enriched in each group were ranked with computeEnrichmentScore.

### snATAC-seq preprocessing and quality control

ATAC fragment files and filtered feature-barcode matrices were analyzed with ArchR (89), using the hg38 genome annotation. CSF and PBMC libraries were processed together for peak calling and dimensionality reduction; subsequent analyses were restricted to CSF nuclei. Barcodes were restricted to those present in the filtered gene-expression matrices. Nuclei were required to have at least 1,000 unique fragments and a transcription start site (TSS) enrichment score of at least 5. Chromosomes M and Y were excluded. Doublet scores were calculated with addDoubletScores (k = 10; five simulation trials), followed by filterDoublets (filterRatio = 1). RNA annotations and participant metadata were transferred by matching sample identifiers and cell barcodes. The final dataset contained 38,500 CSF nuclei with matching RNA annotations from 13 participants, including 7 PWH and 6 PWoH.

### snATAC-seq chromatin accessibility analysis

Coverage replicates were generated by RNA-defined cell type with addGroupCoverages (minCells = 40; 2–5 replicates; sampleRatio = 0.8). Peaks were called with MACS2 (90) using a shift of −75 bp, an extension size of 150 bp, --nomodel --nolambda, a q-value cutoff of 0.1 and an ArchR reproducibility requirement of two replicates. Summits were extended by 250 bp on each side and combined across cell types to obtain 336,429 fixed-width, 501-bp peaks. Iterative latent semantic indexing (LSI) was performed on the peak matrix with two iterations, 25,000 variable features and dimensions 1-30. Depth-associated components were filtered at a correlation cutoff of 0.75, retaining 29 components. Sample effects were corrected with Harmony (83), using sample identity as the grouping variable. CSF myeloid nuclei were clustered on the existing global Harmony components using Louvain clustering through Seurat’s addClusters. Resolutions of 0.5-1.5 were examined with clustree (84), and resolution 0.8 was used to define nine ATAC programs. For each RNA-defined cell type, we calculated the percentage of nuclei assigned to each ATAC program. Participant contributions were expressed as percentages within each program.

### Transcription factor motif analysis

Position weight matrices for 633 human motifs were obtained from the JASPAR2020 CORE collection (91), retaining the latest version of each model. Motifs were matched to peaks with motifmatchr (P <5 × 10⁻ ^5^), and chromVAR deviation Z-scores (92) were calculated through ArchR using 50 sets of background peaks matched for GC content and mean accessibility. MGLs were compared with a pooled background of CSF CD14 monocytes, dendritic cells, and BAMs. Motifs with an FDR ≤0.01 and a mean Z-score difference ≥1 were considered enriched. The 14 enriched models with the lowest FDR were plotted on the CSF UMAP. The full enriched set was grouped by motif family. For UMAP display, scores were clipped at each motif’s 1st and 99th percentiles and rescaled to 0-1.

### Differential chromatin accessibility and RNA-ATAC comparisons

Cell-level ATAC comparisons used the Wilcoxon rank-sum test in ArchR getMarkerFeatures, with matching for TSS enrichment and log_10_ fragment counts. Matrices were analyzed without binarization, and P values were adjusted using Benjamini–Hochberg FDR. Peak accessibility in MGLs was compared with that in other CSF cell types represented by at least 25 nuclei. Significance required FDR <0.01 and absolute log_2_ fold change >0.5. Peaks were annotated to their nearest gene. HIV-associated peaks were identified within MGLs by comparing PWH with PWoH, using reads-in-TSS normalization and maxCells = 1,000. Significance required FDR ≤0.05 and absolute log_2_ fold change ≥1. RNA expression and ATAC gene scores were compared between PWH and PWoH within MGLs. Gene scores were calculated with ArchR’s default model and tested using reads-in-TSS normalization and maxCells = 1,000. RNA expression was normalized with Seurat LogNormalize (scale factor = 10,000) and tested with FindMarkers (Wilcoxon test). RNA changes required adjusted P <0.1 and absolute log2 fold change >0.5; gene-score changes required FDR ≤0.1 and either log_2_ fold change ≥0.5 or log_2_ fold change <−0.5. Genes meeting both sets of criteria were matched by name, and their fold-change directions were compared. Aggregated MGL accessibility tracks were generated with ArchR plotBrowserTrack, grouped by RNA-defined *CCL2* state or HIV status and normalized to reads in TSS.

### CSF proteomics

CSF supernatant was profiled using the Olink Reveal assay, which applies Proximity Extension Assay technology paired with next-generation sequencing readout to profile up to 1034 proteins. Olink proteomics data were processed in RStudio using the provided OlinkAnalyze R package. Intensity normalized NPX values of all targets were used for the analysis. The unresolvable heterodimers: “KIR2DL2_KIR2DL3”, “DEFB103A_DEFB103B”, “RAET1L_ULBP2”, “MICA_MICB”, “NCF1C_NCF1”, “EBI3_IL27”, “IL12A_IL12B” were duplicated and each component of the dimer was assigned one of the duplicates apart from IL12B, which had a separate independent target assay and EBI3, which was removed to ensure robustness of IL27 among enriched pathways. PCA_Anova using the PC1 was carried out in order to rule out dependence of NPX values on the covariates age, sex, race and ethnicity. Gene-wise Welch 2-sample t-tests for comparisons between PWH and PWoH were carried out using the olink_ttest function of the OlinkAnalyze R package, adjusting for multiple-testing using the Benjamini-Hochberg correction. Pathway enrichments were carried out using the fgsea R package ranking by t-statistic, including all pathways of the Hallmark, Reactome and Gene Ontology Molecular Function gene sets. Leading edge genes from significantly enriched pathways were analyzed for the number of independent pathways they co-occurred in and the list of the top 30 most often occurring leading edge genes was visualized.

### Quantification and statistical analysis

All analyses were run in R v4.4.1. Tests were two-sided, and an adjusted P or q value below 0.05 was considered significant unless stated otherwise. Participant characteristics were summarized as median (IQR) for continuous variables and n (%) for categorical variables, with categorical variables compared using Fisher’s exact test. Continuous participant characteristics, cell type frequencies (with the participant as the unit of analysis), and factor scores were compared between PWH and PWoH using the Wilcoxon rank-sum test. Within-group associations were assessed using Pearson correlation, and the HIV status × CCL4 interaction was tested in an ordinary least-squares linear model.

## Data availability

snRNA-seq and ATAC-seq data for all CSF participants and six brain tissue donors (BP1-3; BC1-3) have been previously deposited at dbGaP under the accession number phs004745.v1.p1; five additional brain tissue samples (BP4-8) have been deposited at dbGaP as part of the current publication, and are publicly available as of the date of publication. All original code has been deposited at GitHub (https://github.com/Kleinstein-Lab/CSF_brain_MGL_HIV) and is publicly available as of the date of publication. Any additional information required to reanalyze the data reported in this paper is available from the lead contact upon request. Values for all data points in graphs are reported in the Supporting Data Values file.

## AI disclosures

After the initial manuscript was drafted by the authors, Google Gemini (Gemini 4 Argon) was used to polish grammar, wording, and flow (October 25, 2026). The authors reviewed, edited, and verified all AI-assisted text and assume full responsibility for ensuring the integrity and accuracy of the content presented in this article.

## ACKNOWLEDGEMENTS

The authors thank the research participants, Ms. Jennifer Chiarella and Allison Nelson, and the Yale Center for Genome Analysis. This publication was made possible by funding from the National Institutes of Health (NIH; see funding section for details), along with shared resources from NIH funding through the National Institute of Mental Health (NIMH), National Institute on Aging (NIA), National Institute on Drug Abuse (NIDA), and National Institute of Neurological Disorders and Stroke (NINDS) by the following contract numbers: Texas NeuroHIV Research Center (TNRC): 75N95023C00016; California NeuroHIV Tissue Network (CNTN): 75N95023C00014; National Neurological AIDS Bank (NNAB): 75N95023C00017; Manhattan HIV Brain Bank (MHBB): 75N95023C00015; Washington University in St. Louis School of Medicine (WUSM): 75N95024C00027; Data Coordinating Center (DCC): 75N95023C00013.

Its contents are solely the responsibility of the authors and do not necessarily represent the official views of the National NeuroHIV Tissue Consortium or the National Institutes of Health.

## Author contributions

Conceptualization: PF, SFF, MJC

Methodology: PF, CL, MJC, BO, BD, APSP, SHK, SFF, SM

Software: PF, CL, SM, LHR, XX, MJC

Validation: PF, SHK, MJC, SFF

Formal Analysis: PF, CL, LB, LHR, MJC, SFF

Investigation: PF, MJC, LHR, CL, BO, BD, APSP, FMR, NS, DZ, MP, JC, SS, SFF

Resources: MJC, SHK, SS, SFF

Data curation: PF, DZ, SM, SFF

Writing – original draft: PF, SFF

Writing – review & editing: PF, MJC, CL, LB, BO, BD, APSP, XX, DZ, SM, MP, JC, SS, FMR, NS, LHR, SHK, SFF

Visualization: PF, CL, SFF Supervision: SHK, MJC, SFF

Project administration: PF, SFF

Funding acquisition: SS, MJC, SFF

## Supplemental Data

### Supplementary Figures

**Figure S1.**
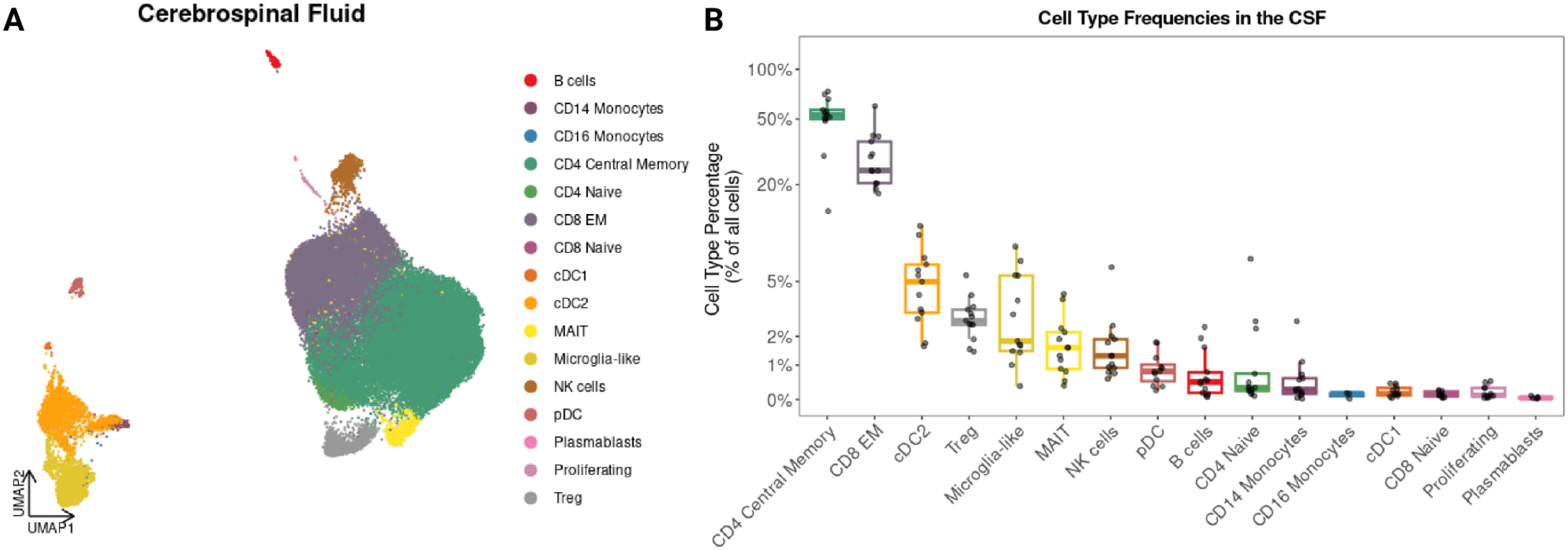
Cell type composition in the CSF. UMAP projection **(A)** and boxplots showing frequencies **(B)** of 16 broad cell types across 44,697 CSF nuclei identified in the cerebrospinal fluid of seven people with and six people without HIV. In **(B)**, boxes indicate the 25th–75th percentiles, center lines represent medians, whiskers extend to 1.5 × IQR, and dots represent individual participants. EM, effector memory; cDC, conventional dendritic cells; MAIT, mucosal-associated invariant T cells; NK, natural-killer; pDC, plasmacytoid dendritic cells; Treg, regulatory T cells.

**Figure S2.**
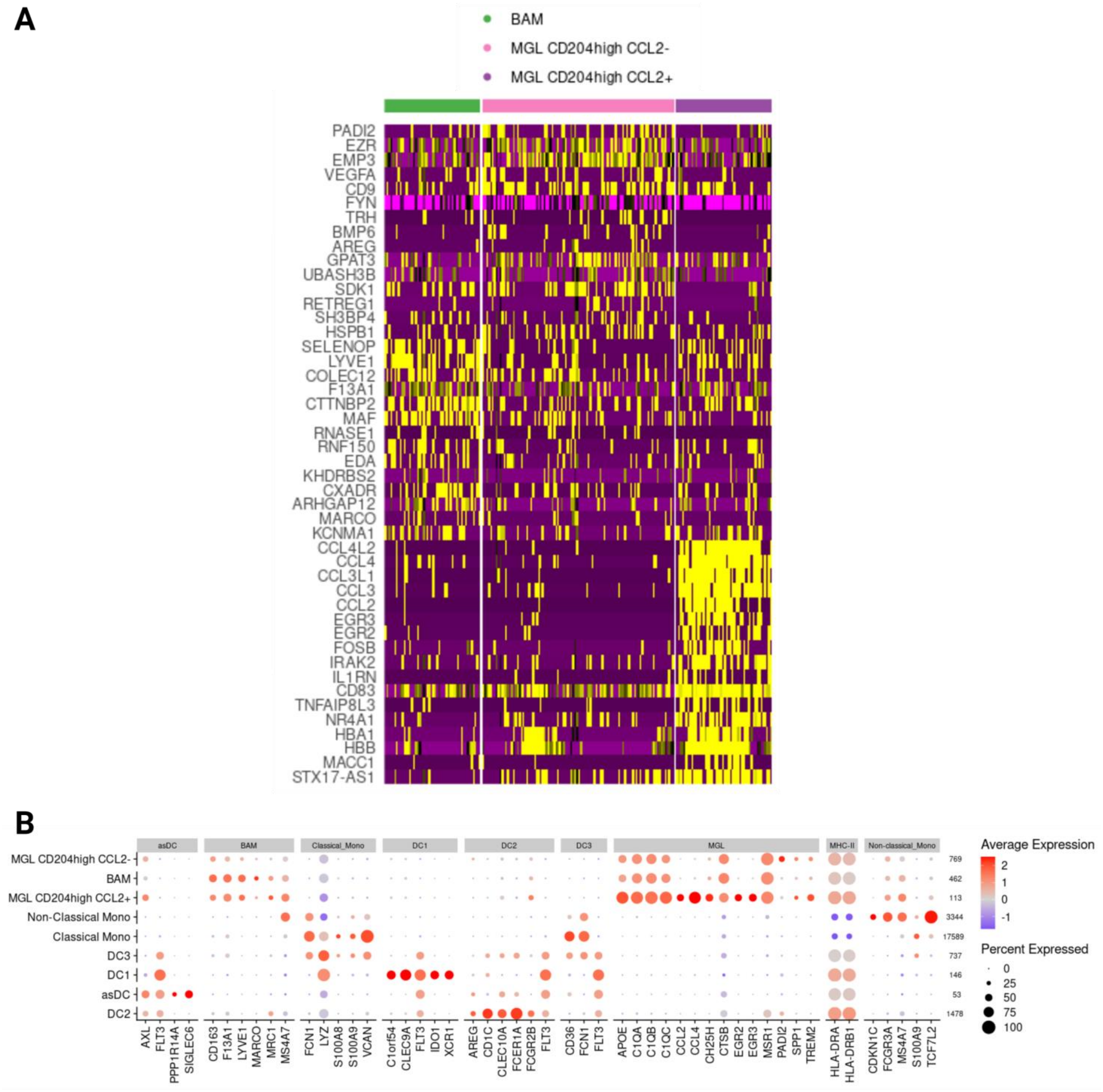
Single-cell characterization and compositional analysis of CSF myeloid cell populations. **(A)** Heatmap illustrating gene expression profiles across BAM, MGL CD204^high^ *CCL2*^−^, and MGL CD204^high^ *CCL2*^+^ populations in the CSF. The top 20 differentially expressed genes are shown for each subset compared to the other two (average log2 fold-change > 1 and Wilcoxon rank-sum test p-value < 0.05). **(B)** Dot plot showing the average expression level (color scale) and percentage of expressing cells (dot size) for canonical marker genes across all identified myeloid cell subsets in CSF and PBMC.

**Figure S3.**
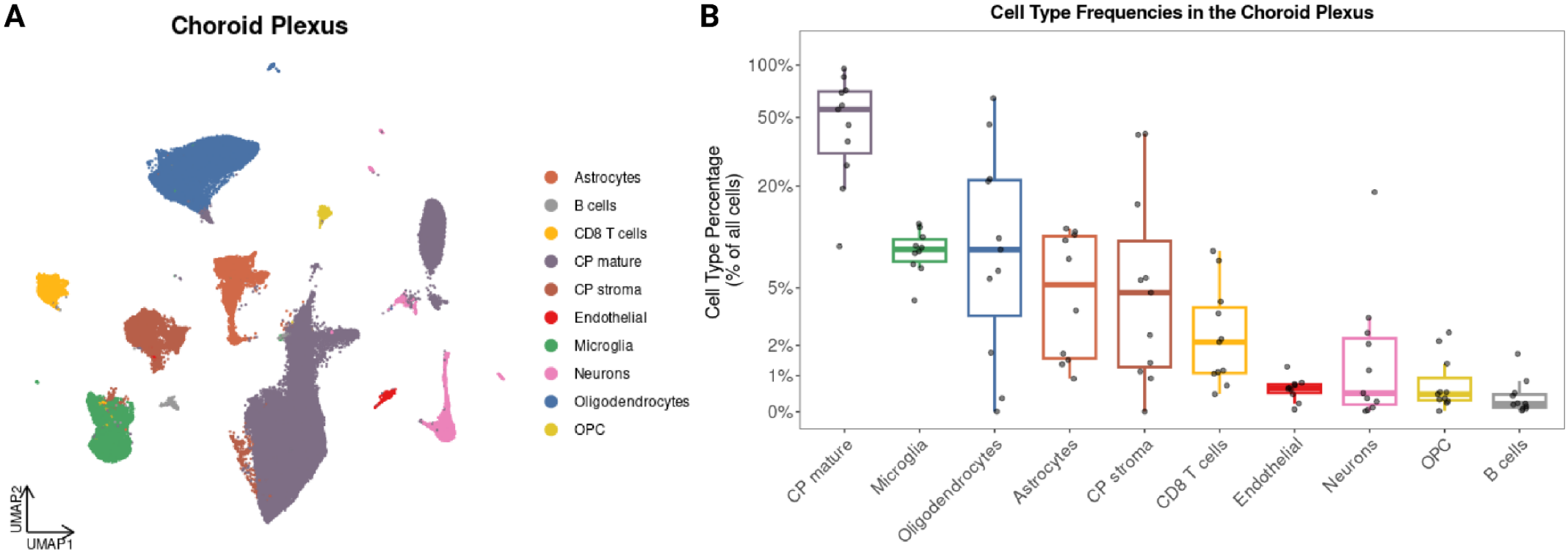
Cell type composition in brain tissue. UMAP projection **(A)** and boxplots showing frequencies **(B)** of 10 broad cell types across 115,725 brain nuclei identified in the brain tissue of eight people with and three people without HIV. In (B), boxes indicate the 25th–75th percentiles, center lines represent medians, whiskers extend to 1.5 × IQR, and dots represent individual participants. CP, choroid plexus; OPC, oligodendrocyte progenitor cells.

**Figure S4.**
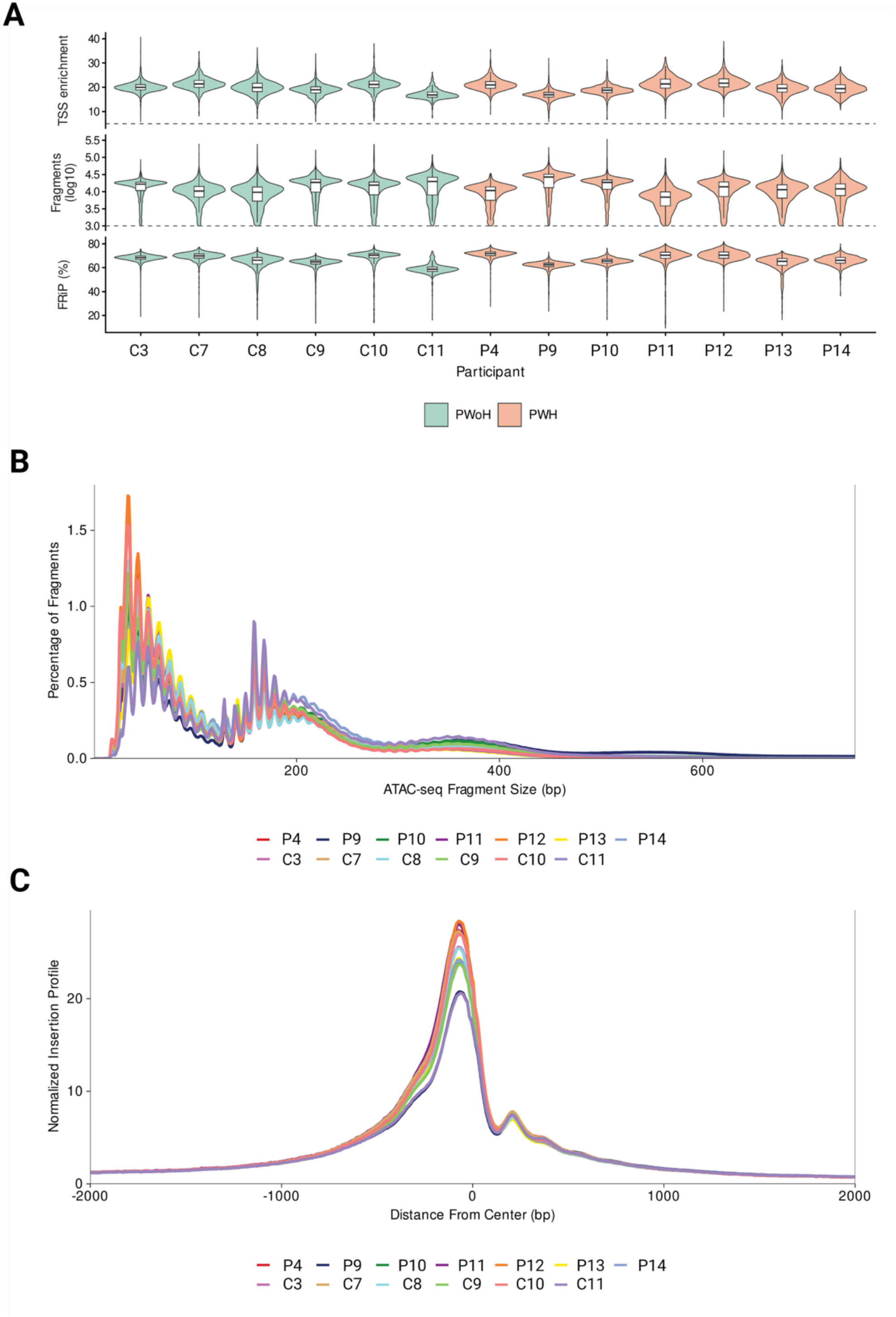
Quality control of CSF single-nucleus ATAC-seq data. **(A)** Violin plots showing TSS enrichment, log10 unique fragment counts and fraction of reads in peaks (FRiP) across 38,500 retained CSF nuclei from 7 PWH and 6 PWoH. Boxplots indicate the median and interquartile range. Dashed lines mark the filtering thresholds of TSS enrichment ≥5 and unique fragments ≥1,000. Green and orange indicate PWoH and PWH, respectively. Box plots indicate the median (center line), 25th–75th percentiles (box bounds), and 1.5 × IQR (whiskers). **(B)** Fragment-length distributions of retained CSF nuclei, with each line representing one participant. **(C)** Normalized ATAC insertion profiles within 2 kb of transcription start sites. Colors denote participants and are shared with panel B.

**Figure S5.**
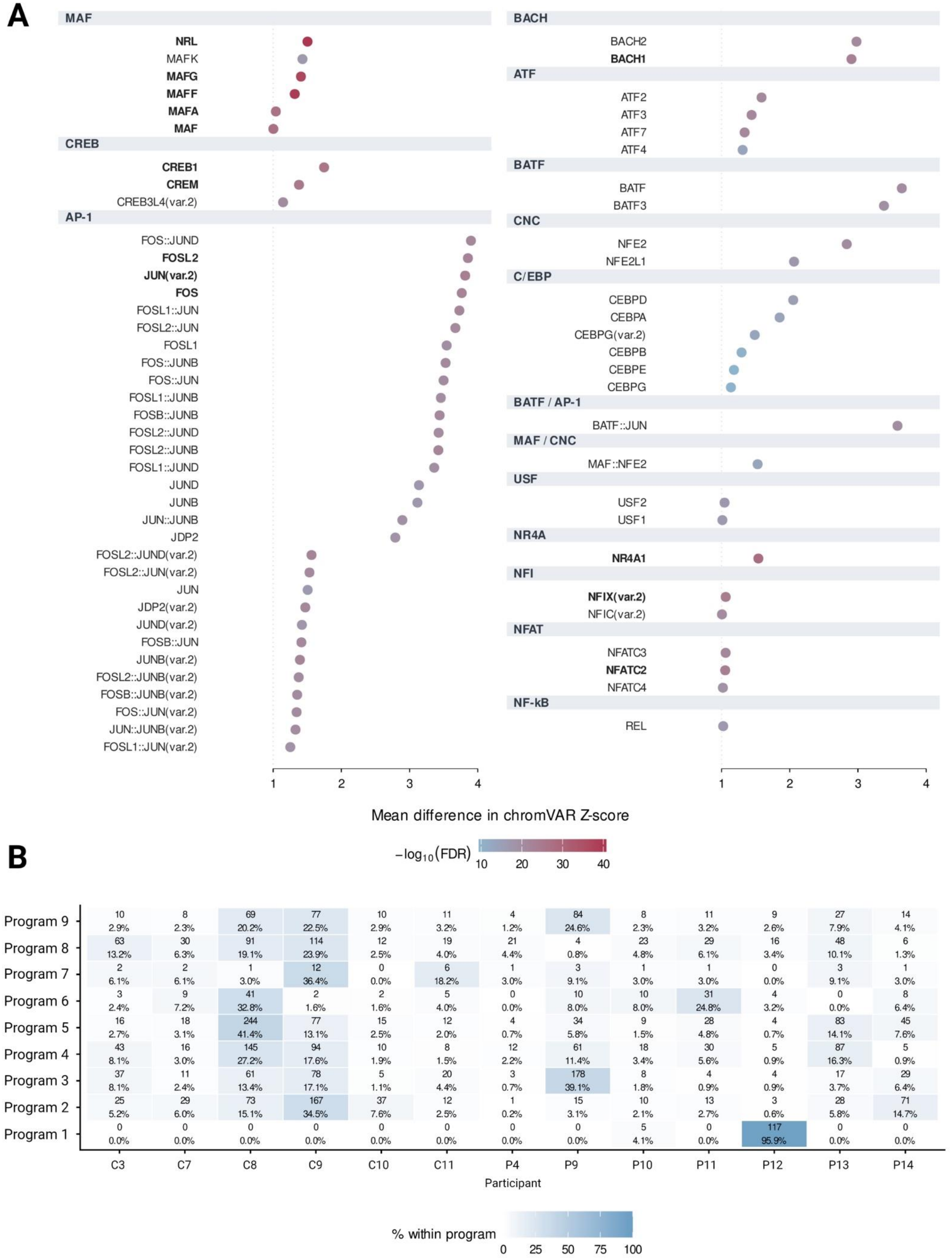
MGL-enriched motifs and participant representation of ATAC programs. **(A)** Dot plot of all 66 motif models enriched in CSF MGLs compared with other CSF myeloid cells (FDR ≤0.01; mean chromVAR deviation Z-score difference ≥1), grouped by motif family. The x-axis shows the mean difference in chromVAR deviation Z-score, and color indicates −log10(FDR). Bold labels identify the 14 motifs displayed in Figure 2A. **(B)** Heatmap showing participant contributions to the nine ATAC programs across CSF myeloid nuclei. Each tile shows the number of nuclei and percentage of the program total contributed by that participant; color indicates the percentage.

**Figure S6.**
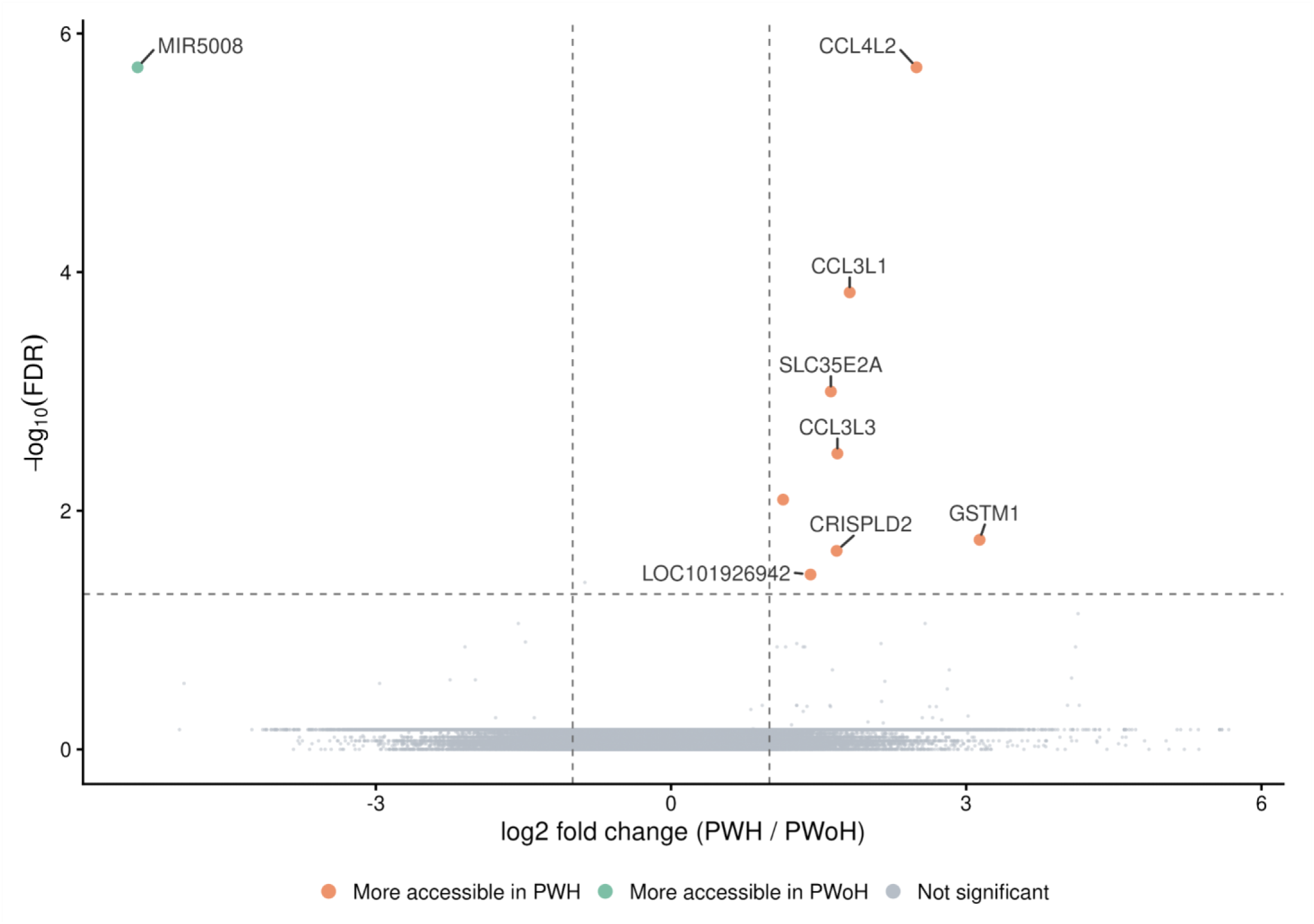
HIV-associated differential chromatin accessibility in CSF MGLs. Volcano plot comparing peak accessibility in MGLs from PWH and PWoH using cell-level Wilcoxon testing with matching for TSS enrichment and fragment counts. Each point represents a peak; the x-axis shows log2 fold change (PWH/PWoH), and the y-axis shows −log10(FDR). Peaks meeting FDR ≤0.05 and |log2FC| ≥1 are colored orange when more accessible in PWH (8 peaks) and green when more accessible in PWoH (1 peak). Gray denotes peaks not meeting both thresholds. Dashed lines indicate the significance and fold-change thresholds. Significant peaks are labeled by their nearest gene, with one label per gene.

### Supplementary Tables

**Table S1.** Characteristics of study participants enrolled for CSF studies.

|  | **CSF single-cell multiome group¶** |  |  | **CSF proteomics group** |  |  |
|  | PWH<br>(n=7) | PWoH<br>(n=6) | *P-value*\* | PWH<br>(n=28) | PWoH<br>(n=19) | *P-value*\* |
|---|---|---|---|---|---|---|
| **Age (y), median (IQR)** | 59 (55.5-64) | 59.5 (54.5-66.7) | 0.773 | 58 (51.7-62.2) | 52 (37-59.5) | 0.079 |
| **Female sex assigned at birth, n (%)** | 4 (57.1) | 2 (33.3) | 0.592 | 9 (32.1) | 9 (47.4) | 0.365 |
| **Race/ethnicity, n (%)** |  |  | 0.592 |  |  | 0.521 |
| White | 3 (42.9) | 4 (66.7) |  | 11 (39.3) | 9 (47.4) |  |
| Black or African American | 4 (57.1) | 2 (33.3) |  | 16 (57.1) | 8 (42.1) |  |
| Other | 0 (0) | 0 (0) |  | 1 (3.6) | 2 (10.5) |  |
| **Hispanic or Latino ethnicity, n (%)** | 1 (14.3) | 0 (0) | >0.99 | 2 (7.1) | 2 (10.5) | >0.99 |
| **Years of education, median (IQR)** | 15 (12-17) | 16.5 (15-19) | 0.31 | 14 (12.5-17)§ | 14 (13-18) | 0.676 |
| **Smoking status, n (%)** |  |  | >0.99 |  |  | 0.341 |
| Current | 2 (28.6) | 2 (33.3) |  | 7 (25.9)§ | 8 (42.1) |  |
| Former/Never | 5 (71.4) | 4 (66.7) |  | 20 (74.1) | 11 (57.9) |  |
| **Substance use disorder, n (%)** | 4 (57.1) | 2 (33.3) | 0.592 | 14 (50.0) | 5 (26.3) | 0.136 |
| **Alcohol use disorder, n (%)** | 1 (14.3) | 3 (50) | 0.265 | 8 (28.6) | 3 (15.8) | 0.484 |
| **Viro-immunological features, median (IQR)** |  |  |  |  |  |  |
| CD4 count, cells/µL | 470 (401.5-651.5) | 1020 (690-1063) | 0.101 | 598 (460-804) | 988 (562-1070) | **0.033** |
| CD4/CD8 ratio | 1.04 (0.58-1.13) | 2.89 (2.46-4.10) | **0.013** | 1.05 (0.52-1.36) | 2.31 (1.67-3.21) | **<0.01** |
| CD4 nadir, cells/µL | 324 (81.5-495.5) | NA |  | 235 (44.2-458) | NA |  |
| Years on ART | 16 (10.5-21) | NA |  | 17.5 (11.7-24.2) | NA |  |
| Plasma VL, suppressed† | 7 (100) | NA |  | 28 (100) | NA |  |
| CSF VL, suppressed† | 7 (100) | NA |  | 28 (100) | NA |  |
| CSF WBC, cells/µL | 1 (0.5-1.5) | 1 (1-1.75) | 0.476 | 2 (1-2.25) | 1 (1-1) | **0.213** |
| CSF protein, mg/dL | 47.1 (42.55-55.8) | 40.5 (33.1-52.5) | 0.533 | 40.1 (34.2-50.1) | 32.1 (28.6-40.9) | **0.027** |
| **ART regimen, n (%)** |  |  |  |  |  |  |
| 2-drug regimen | 3 (42.9) | NA |  | 10 (35.7) | NA |  |
| INSTI-based | 7 (100) | NA |  | 24 (85.7) | NA |  |

CSF, cerebrospinal fluid; VL, viral load; WBC, white blood count; INSTI, integrase strand transfer inhibitor
¶All participants in the single-cell multiome group are also part of the CSF proteomics group.
†Viral suppression in both blood and CSF was defined as HIV-1 RNA < 50 copies/mL.
§Missing for 1 PWH.
\*Statistical comparisons were performed using the Wilcoxon rank-sum test for continuous variables and the Fisher’s exact test for categorical variables.

**Table S2.** Characteristics of study participants in brain tissue dataset.

| **Donor** | **Age at death** | **Sex assigned at birth** | **Race / Ethnicity** | **PMI (hours)** | **CD4 count,** cells/µL | **CD4 nadir**, cells/µL | **Years with HIV** | **Plasma VL**, last (copies/mL) | **Months since last plasma VL** |
|---|---|---|---|---|---|---|---|---|---|
| BP1 | 52.1 | Male | White | 4 | 166 | 93 | 24 | 123 | 4.2 |
| BP2 | 49.3 | Male | White | 6 | 100 | 100 | 16 | <50 | 1.4 |
| BP3 | 64.9 | Male | Black or African American | 30 | 377 | 377 | 28 | 41 | 3.7 |
| BP4 | 54.9 | Female | White | 7.87 | 74 | 11 | 11 | <500 | 4.3 |
| BP5 | 44.4 | Male | Black or African American | 7.17 | 69 | 31 | 18 | 205 | 10.6 |
| BP6 | 55.7 | Male | White | 25.25 | 190 | 115 | 24 | 1655 | 2.8 |
| BP7 | 43 | Male | Black or African American | 6 | 49 | 49 | 13 | 35702 | 0.3 |
| BP8 | 47.8 | Female | White | 27.55 | 298 | 235 | 19 | 241693 | 2 |
| BC1 | 61.6 | Male | White | 21.7 | NA | NA | NA | NA | NA |
| BC2 | 54.1 | Male | Black or African American | 29.7 | NA | NA | NA | NA | NA |
| BC3 | 52.9 | Male | White | 12.5 | NA | NA | NA | NA | NA |

BP1-BP8 (Brain tissue PWH) refer to tissue donors with HIV. BC1-BC3 (Brain tissue Controls) refer to tissue donors without HIV.
PMI, post-mortem interval; VL, viral load

## REFERENCES

1. Rustenhoven J, and Kipnis J. Brain borders at the central stage of neuroimmunology. Nature. 2022;612(7940):417–29.

2. Klein RS, et al. Infectious immunity in the central nervous system and brain function. Nat Immunol. 2017;18(2):132–41.

3. Vasek MJ, et al. A complement-microglial axis drives synapse loss during virus-induced memory impairment. Nature. 2016;534(7608):538–43.

4. Cole JH, et al. Increased brain-predicted aging in treated HIV disease. Neurology. 2017;88(14):1349–57.

5. Filippidis P, and Farhadian SF. Smoldering in the sanctuary: HIV-associated brain injury in the ART era. J Clin Invest. 2026;136(9).

6. Lam JO, et al. Comparison of dementia risk after age 50 between individuals with and without HIV infection. AIDS. 2021;35(5):821–8.

7. Lam JO, et al. Comparison of dementia incidence and prevalence between individuals with and without HIV infection in primary care from 2000 to 2016. AIDS. 2022;36(3):437–45.

8. Cantoni C, et al. A single-cell compendium of human cerebrospinal fluid identifies disease-associated immune cell populations. J Clin Invest. 2025;135(1).

9. Du S, et al. Diversity and immune dynamics of choroid plexus macrophages are shaped by distinct developmental origins. Nat Neurosci. 2026;29(3):717–31.

10. Vara-Perez M, and Movahedi K. Border-associated macrophages as gatekeepers of brain homeostasis and immunity. Immunity. 2025;58(5):1085–100.

11. Cochrane CR, et al. Intact HIV Proviruses Persist in the Brain Despite Viral Suppression with ART. Ann Neurol. 2022;92(4):532–44.

12. Honeycutt JB, et al. HIV persistence in tissue macrophages of humanized myeloid-only mice during antiretroviral therapy. Nat Med. 2017;23(5):638–43.

13. Ko A, et al. Macrophages but not Astrocytes Harbor HIV DNA in the Brains of HIV-1-Infected Aviremic Individuals on Suppressive Antiretroviral Therapy. J Neuroimmune Pharmacol. 2019;14(1):110–9.

14. Tang Y, et al. Brain microglia serve as a persistent HIV reservoir despite durable antiretroviral therapy. J Clin Invest. 2023;133(12).

15. Donoso M, et al. Identification, Quantification, and Characterization of HIV-1 Reservoirs in the Human Brain. Cells. 2022;11(15).

16. Plaza-Jennings AL, et al. HIV integration in the human brain is linked to microglial activation and 3D genome remodeling. Mol Cell. 2022;82(24):4647–63 e8.

17. Schlachetzki JC, et al. Gene expression and chromatin conformation of microglia in virally suppressed people with HIV. Life Sci Alliance. 2024;7(10).

18. Sun W, et al. Persistence of intact HIV-1 proviruses in the brain during antiretroviral therapy. Elife. 2023;12.

19. Agbey C, et al. Expression of HIV envelope protein in the human central nervous system. AIDS. 2025;39(7):788–97.

20. Jamal Eddine J, et al. HIV transcription persists in the brain of virally suppressed people with HIV. PLoS Pathog. 2024;20(8):e1012446.

21. Anthony IC, et al. Influence of HAART on HIV-related CNS disease and neuroinflammation. J Neuropathol Exp Neurol. 2005;64(6):529–36.

22. Byrnes SJ, et al. Neuroinflammation associated with proviral DNA persists in the brain of virally suppressed people with HIV. Front Immunol. 2025;16:1570692.

23. Esaulova E, et al. Single-cell RNA-seq analysis of human CSF microglia and myeloid cells in neuroinflammation. Neurol Neuroimmunol Neuroinflamm. 2020;7(4).

24. Farhadian SF, et al. HIV viral transcription and immune perturbations in the CNS of people with HIV despite ART. JCI Insight. 2022;7(13).

25. Farhadian SF, et al. Single-cell RNA sequencing reveals microglia-like cells in cerebrospinal fluid during virologically suppressed HIV. JCI Insight. 2018;3(18).

26. Bennett FC, et al. A Combination of Ontogeny and CNS Environment Establishes Microglial Identity. Neuron. 2018;98(6):1170–83 e8.

27. Keren-Shaul H, et al. A Unique Microglia Type Associated with Restricting Development of Alzheimer’s Disease. Cell. 2017;169(7):1276–90 e17.

28. Martins-Ferreira R, et al. The Human Microglia Atlas (HuMicA) unravels changes in disease-associated microglia subsets across neurodegenerative conditions. Nat Commun. 2025;16(1):739.

29. Silvin A, et al. Dual ontogeny of disease-associated microglia and disease inflammatory macrophages in aging and neurodegeneration. Immunity. 2022;55(8):1448–65 e6.

30. Du S, et al. Brain-engrafted monocyte-derived macrophages from blood and skull-bone marrow exhibit distinct properties. Neuron. 2026;114(11):1986–2005 e9.

31. Sankowski R, et al. Multiomic spatial landscape of innate immune cells at human central nervous system borders. Nat Med. 2024;30(1):186–98.

32. Belk JA, et al. Somatic mutations reveal the ontogeny of microglia in human ageing. Nature. 2026;658(8137):963–71.

33. Morgello S, et al. The National NeuroAIDS Tissue Consortium: a new paradigm in brain banking with an emphasis on infectious disease. Neuropathol Appl Neurobiol. 2001;27(4):326–35.

34. Villani AC, et al. Single-cell RNA-seq reveals new types of human blood dendritic cells, monocytes, and progenitors. Science. 2017;356(6335).

35. Sun R, and Jiang H. Border-associated macrophages in the central nervous system. J Neuroinflammation. 2024;21(1):67.

36. Stuart T, et al. Comprehensive Integration of Single-Cell Data. Cell. 2019;177(7):1888–902 e21.

37. Goudot C, et al. Aryl Hydrocarbon Receptor Controls Monocyte Differentiation into Dendritic Cells versus Macrophages. Immunity. 2017;47(3):582–96 e6.

38. Kelly LM, et al. MafB is an inducer of monocytic differentiation. EMBO J. 2000;19(9):1987–97.

39. Hanna RN, et al. The transcription factor NR4A1 (Nur77) controls bone marrow differentiation and the survival of Ly6C-monocytes. Nat Immunol. 2011;12(8):778–85.

40. Hamers AA, et al. Deficiency of Nuclear Receptor Nur77 Aggravates Mouse Experimental Colitis by Increased NFkappaB Activity in Macrophages. PLoS One. 2015;10(8):e0133598.

41. Rothe T, et al. The Nuclear Receptor Nr4a1 Acts as a Microglia Rheostat and Serves as a Therapeutic Target in Autoimmune-Driven Central Nervous System Inflammation. J Immunol. 2017;198(10):3878–85.

42. Zhang YJ, et al. NR4A1 regulates cerebral ischemia-induced brain injury by regulating neuroinflammation through interaction with NF-kappaB/p65. Biochem Biophys Res Commun. 2019;518(1):59–65.

43. Buttgereit A, et al. Sall1 is a transcriptional regulator defining microglia identity and function. Nat Immunol. 2016;17(12):1397–406.

44. Gosselin D, et al. Environment drives selection and function of enhancers controlling tissue-specific macrophage identities. Cell. 2014;159(6):1327–40.

45. Liu TY, et al. Activation of Nur77 in microglia attenuates proinflammatory mediators production and protects dopaminergic neurons from inflammation-induced cell death. J Neurochem. 2017;140(4):589–604.

46. Zemke NR, et al. Epigenetic and 3D genome reprogramming during the aging of the human hippocampus. Science. 2026;393(6809):eadt8307.

47. Liao X, et al. Kruppel-like factor 4 regulates macrophage polarization. J Clin Invest. 2011;121(7):2736–49.

48. Lavin Y, et al. Tissue-resident macrophage enhancer landscapes are shaped by the local microenvironment. Cell. 2014;159(6):1312–26.

49. Gantke T, et al. Regulation and function of TPL-2, an IkappaB kinase-regulated MAP kinase kinase kinase. Cell Res. 2011;21(1):131–45.

50. Kawagoe T, et al. Sequential control of Toll-like receptor-dependent responses by IRAK1 and IRAK2. Nat Immunol. 2008;9(6):684–91.

51. O’Neill LA, et al. A guide to immunometabolism for immunologists. Nat Rev Immunol. 2016;16(9):553–65.

52. Sinclair LV, et al. Control of amino-acid transport by antigen receptors coordinates the metabolic reprogramming essential for T cell differentiation. Nat Immunol. 2013;14(5):500–8.

53. Waschbusch D, et al. Rab32 interacts with SNX6 and affects retromer-dependent Golgi trafficking. PLoS One. 2019;14(1):e0208889.

54. Chen Y, et al. An atlas of immune cell transcriptomes in human immunodeficiency virus-infected immunological non-responders identified marker genes that control viral replication. Chin Med J (Engl). 2023;136(22):2694–705.

55. Parsons WH, et al. AIG1 and ADTRP are atypical integral membrane hydrolases that degrade bioactive FAHFAs. Nat Chem Biol. 2016;12(5):367–72.

56. Filippidis P, et al. Central nervous system B cell multiomics reveals a legacy of immune dysregulation in long-term treated HIV infection. Sci Adv. 2026;12(29):eaee1278.

57. Kaul M, and Lipton SA. Chemokines and activated macrophages in HIV gp120-induced neuronal apoptosis. Proc Natl Acad Sci U S A. 1999;96(14):8212–6.

58. Kitai R, et al. Role of MIP-1beta and RANTES in HIV-1 infection of microglia: inhibition of infection and induction by IFNbeta. J Neuroimmunol. 2000;110(1-2):230–9.

59. Ojeda-Juarez D, et al. Lipocalin-2 mediates HIV-1 induced neuronal injury and behavioral deficits by overriding CCR5-dependent protection. Brain Behav Immun. 2020;89:184–99.

60. Garber C, et al. T cells promote microglia-mediated synaptic elimination and cognitive dysfunction during recovery from neuropathogenic flaviviruses. Nat Neurosci. 2019;22(8):1276–88.

61. Menassa DA, et al. The spatiotemporal dynamics of microglia across the human lifespan. Dev Cell. 2022;57(17):2127–39 e6.

62. Askew K, et al. Coupled Proliferation and Apoptosis Maintain the Rapid Turnover of Microglia in the Adult Brain. Cell Rep. 2017;18(2):391–405.

63. Reu P, et al. The Lifespan and Turnover of Microglia in the Human Brain. Cell Rep. 2017;20(4):779–84.

64. Brown A, et al. Osteopontin enhances HIV replication and is increased in the brain and cerebrospinal fluid of HIV-infected individuals. J Neurovirol. 2011;17(4):382–92.

65. Burdo TH, et al. Osteopontin is increased in HIV-associated dementia. J Infect Dis. 2008;198(5):715–22.

66. Shabangu CS, et al. SPP1+ Microglia Are Associated with Neuroimmune Rewiring and Glutamatergic Neuronal Injury in ART-Suppressed People Living with HIV. bioRxiv. 2026.

67. Loganathan S, et al. Osteopontin knockdown reverses HIV-induced cognitive deficits and influences motivation-related behavior. Brain Behav Immun. 2026;131:106168.

68. Rentsendorj A, et al. Osteopontin depletion in macrophages perturbs proteostasis via regulating UCHL1-UPS axis and mitochondria-mediated apoptosis. Front Immunol. 2023;14:1155935.

69. De Schepper S, et al. Perivascular cells induce microglial phagocytic states and synaptic engulfment via SPP1 in mouse models of Alzheimer’s disease. Nat Neurosci. 2023;26(3):406–15.

70. Calvez M, et al. Osteopontin counters human immunodeficiency virus type 1-induced impairment of neurite growth through mammalian target of rapamycin and beta-integrin signaling pathways. J Neurovirol. 2019;25(3):384–96.

71. Hong S, et al. Complement and microglia mediate early synapse loss in Alzheimer mouse models. Science. 2016;352(6286):712–6.

72. Litvinchuk A, et al. Complement C3aR Inactivation Attenuates Tau Pathology and Reverses an Immune Network Deregulated in Tauopathy Models and Alzheimer’s Disease. Neuron. 2018;100(6):1337–53 e5.

73. Joy MT, et al. CCR5 Is a Therapeutic Target for Recovery after Stroke and Traumatic Brain Injury. Cell. 2019;176(5):1143–57 e13.

74. Thaney VE, et al. IFNbeta Protects Neurons from Damage in a Murine Model of HIV-1 Associated Brain Injury. Sci Rep. 2017;7:46514.

75. Olson LT, et al. Preliminary Validation of the Global Neuropsychological Assessment in Alzheimer’s Disease and Healthy Volunteers. Assessment. 2022;29(4):817–25.

76. Rubin LH, et al. Tablet-Based Cognitive Impairment Screening for Adults With HIV Seeking Clinical Care: Observational Study. JMIR Ment Health. 2021;8(9):e25660.

77. Lee H, et al. Examining cognitive function across the lifespan using a mobile application. Computers in Human Behavior. 2012;28(5):1934–46.

78. Corces MR, et al. An improved ATAC-seq protocol reduces background and enables interrogation of frozen tissues. Nat Methods. 2017;14(10):959–62.

79. Hong F, et al. Novel Assays for Measurement of Total Cell-Associated HIV-1 DNA and RNA. J Clin Microbiol. 2016;54(4):902–11.

80. Spudich S, et al. Persistent HIV-infected cells in cerebrospinal fluid are associated with poorer neurocognitive performance. J Clin Invest. 2019;129(8):3339–46.

81. Zheng GX, et al. Massively parallel digital transcriptional profiling of single cells. Nat Commun. 2017;8:14049.

82. Germain PL, et al. Doublet identification in single-cell sequencing data using scDblFinder. F1000Res. 2021;10:979.

83. Korsunsky I, et al. Fast, sensitive and accurate integration of single-cell data with Harmony. Nat Methods. 2019;16(12):1289–96.

84. Zappia L, and Oshlack A. Clustering trees: a visualization for evaluating clusterings at multiple resolutions. Gigascience. 2018;7(7).

85. Alquicira-Hernandez J, and Powell JE. Nebulosa recovers single-cell gene expression signals by kernel density estimation. Bioinformatics. 2021;37(16):2485–7.

86. Love MI, et al. Moderated estimation of fold change and dispersion for RNA-seq data with DESeq2. Genome Biol. 2014;15(12):550.

87. Milacic M, et al. The Reactome Pathway Knowledgebase 2024. Nucleic Acids Res. 2024;52(D1):D672–D8.

88. Jin S, et al. CellChat for systematic analysis of cell-cell communication from single-cell transcriptomics. Nat Protoc. 2025;20(1):180–219.

89. Granja JM, et al. ArchR is a scalable software package for integrative single-cell chromatin accessibility analysis. Nat Genet. 2021;53(3):403–11.

90. Zhang Y, et al. Model-based analysis of ChIP-Seq (MACS). Genome Biol. 2008;9(9):R137.

91. Fornes O, et al. JASPAR 2020: update of the open-access database of transcription factor binding profiles. Nucleic Acids Res. 2020;48(D1):D87–D92.

92. Schep AN, et al. chromVAR: inferring transcription-factor-associated accessibility from single-cell epigenomic data. Nat Methods. 2017;14(10):975–8.

